# Unbiased Spatial Proteomics with Transcriptome-Directed Regional Targeting in Breast Cancer Tissue

**DOI:** 10.64898/2026.12.18.775288

**Authors:** Ashley Tai, Junxiang Xu, Shaotai Hu, Alec Candib, Margaret Downs, Veronica Jarzabek, Joakin O. Mori, Christopher M. Heaphy, Naomi Yu Ko, Joseph Zaia, Ruben Dries

**Affiliations:** Center for Biomedical Mass Spectrometry, Department of Biochemistry & Cell Biology, Boston University Chobanian & Avedisian School of Medicine, Boston, MA 02118, USA; Section of Hematology and Medical Oncology, Boston University Chobanian & Avedisian School of Medicine and Boston Medical Center, Boston, MA 02118, USA; Data Science Program, Faculty of Computing & Data Sciences, Boston University, Boston, MA 02215, USA; Bioinformatics Graduate Program, Boston University, Boston, MA 02215, USA; Perlmutter Cancer Center, NYU Langone Health, NYU Grossman School of Medicine, 160 E 34th Street, New York NY 10016; Section of Computational Biomedicine, Boston University Chobanian & Avedisian School of Medicine, Boston, MA 02118, USA

**Keywords:** spatial omics, proteomics, mass spectrometry, laser microdissection, multi-modal

## Abstract

Comprehensive spatially resolved molecular profiling of heterogeneous tissue is critical for understanding disease states. Spatial transcriptomics enables visualization and quantitative analysis of the transcriptome at high tissue resolution; however, RNA transcripts provide limited information about protein-protein interactions and cellular signaling pathways. The proteome, which most directly drives tissue function, remains largely unmapped in space. Traditional liquid chromatography-tandem mass spectrometry (LC-MS/MS) proteomic methods utilize bulk tissue homogenization that compromises the spatial context necessary to study cell-to-cell interactions within normal and diseased tissues. Advances in laser microdissection (LMD)-based mass spectrometry (MS) now enable sensitive proteomic profiling of selected tissue regions, but selecting regions requires prior knowledge of tissue heterogeneity. Spatial transcriptomics of an adjacent tissue section can provide this molecular guidance, but translating transcriptome-defined regions into LMD targets across serial sections requires an integrated computational, experimental, and instrumental workflow. Here, we present an end-to-end framework that integrates technical and computational workflows across multiple modalities to link layers of biological regulation and understand tissue heterogeneity. We performed Visium CytAssist transcriptome profiling on a formalin-fixed and paraffin-embedded (FFPE) breast tumor sample. We used Giotto Suite, an R package for spatial multi-omics analysis, to define spatially coherent niches. We then registered these niches onto a serial tissue section for subsequent LMD and bottom-up LC-MS/MS analysis. This practical framework for unbiased spatial proteomics with transcriptome-directed regional targeting is a resource for studying the key molecular mechanisms underlying disease progression.

## Introduction

Spatial transcriptomics is rapidly becoming an established approach for resolving tissue heterogeneity, revealing cellular and niche composition, and the spatial gene-expression programs that organize them [1–3]. However, transcript measurements do not directly capture protein abundance or post-translational regulation, which contribute additional layers of molecular complexity [4–6]. These limitations have motivated growing interest in spatial proteomics. For example, multiplexed antibody-based approaches [7,8] provide detailed spatial protein maps but are limited by the number of targets that can be simultaneously interrogated, the reliance on predefined target panels, and the quality and performance of available antibodies. Alternatively, matrix-assisted laser desorption/ionization mass spectrometry imaging (MALDI-MSI) enables untargeted molecular imaging, although proteome coverage and confident protein identification remain challenging [9–11].

Discovery liquid chromatography-tandem mass spectrometry (LC-MS/MS) enables broad protein identification without predefined molecular targets, but standard bulk tissue workflows do not preserve spatial context. Recent workflows, such as Deep Visual Proteomics (DVP) [12,13], combine tissue imaging, laser microdissection (LMD), and sensitive LC-MS/MS to characterize spatially selected cellular phenotypes [14–16]. While these approaches demonstrate the feasibility of spatially directed proteomics, their sampling is limited by the information provided by morphological features or imaging markers used to distinguish regions. Additional high-dimensional molecular information could reveal tissue heterogeneity not resolved by that. Thus, transcriptome-defined niches could provide a complementary basis for selecting spatially coherent regions with shared expression programs. Beyond guiding LMD, these niches would establish a common regional framework for multi-modal analysis, allowing transcriptional and proteomic variation to be examined jointly within defined tissue microenvironments.

Here, we present an end-to-end framework that connects transcriptome-defined niches to LMD-based proteomics on serial formalin-fixed and paraffin-embedded (FFPE) tissue sections (**Fig. 1**). We demonstrate the approach in a human hormone receptor-positive (HR+) invasive ductal carcinoma specimen, integrating regional transcriptomic and proteomic profiles to examine RNA–protein concordance across tissue niches. The framework combines established experimental platforms with computational tools for niche identification, registration, and multi-modal analysis. It can therefore be implemented in laboratories with access to spatial transcriptomics, LMD, and LC-MS/MS, without requiring additional specialized or custom-built instrumentation.

**Figure 1.**
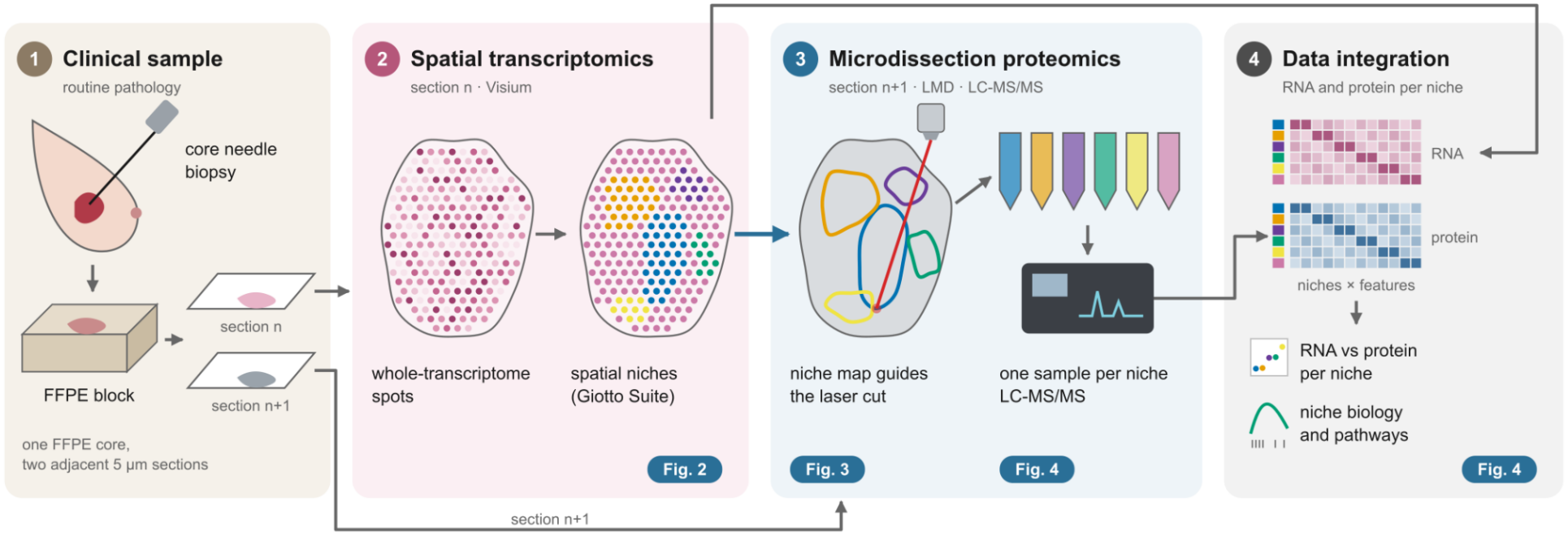
Framework for transcriptome-guided LMD-based proteomics of a clinical sample. Workflow schematic, blue figure labels indicate where more specific details are discussed. **(1)** Clinical core needle biopsy extraction, FFPE block creation, and tissue processing. **(2)** Spatial transcriptomic profiling on section *n*, followed by data (pre-)processing and creation of spatial contiguous niches. **(3)** Transfer of the niche map by registration onto section *n*+1 on a membrane slide, niche collection by LMD, and sample analysis by LC-MS/MS. **(4)** Transcriptome and proteome integration and analysis.

## Results

### Spatial transcriptomics defines contiguous niches as dissection targets

To select regions suitable for LMD-based proteomics, we first characterized the cellular and molecular organization of a core needle biopsy from a patient with HR+ invasive ductal carcinoma. A single FFPE section was profiled with Visium CytAssist, yielding 2,855 spots and 18,468 detected genes. To estimate the cell-type composition of each 55 µm spot, we applied spatial dampened weighted least squares (DWLS) deconvolution [17] with a single-cell RNA-sequencing (RNA-seq) reference built from HR+ tumors of a published breast cancer atlas [18] (**Fig. 2a; Supp. Fig. 1a–c**). Spots had a median of 2,051 detected genes and 2,725 unique molecular identifier (UMI) counts **(Supp. Fig. 1d, e)**. The sample was dominated by cancer associated fibroblasts (CAFs) (mean 39% per spot), with patches of normal luminal and basal myo-epithelial cells (20%), cancer epithelial cells (13%), endothelial cells (13%), and sparse immune cells (T and natural killer [NK] cells, 2%; plasma cells, < 1%) (**Fig. 2a, b; Supp. Fig. 1f**). Estimated proportions agreed with the expression of canonical markers of each cell type, although rare immune populations such as CD8+ T cells and dendritic cells were more difficult to quantify. Each cell-type compartment occupied distinct but partially overlapping territories. Most spots contained mixtures of cell types (**Fig. 2b**). Tissue regions in this tumor were therefore defined not by a single cell type, but by combinations of cell types and the expression programs they jointly establish. This motivated us to define regions by spatially organized expression programs rather than by individual cell types or large-scale tissue organization.

**Figure 2.**
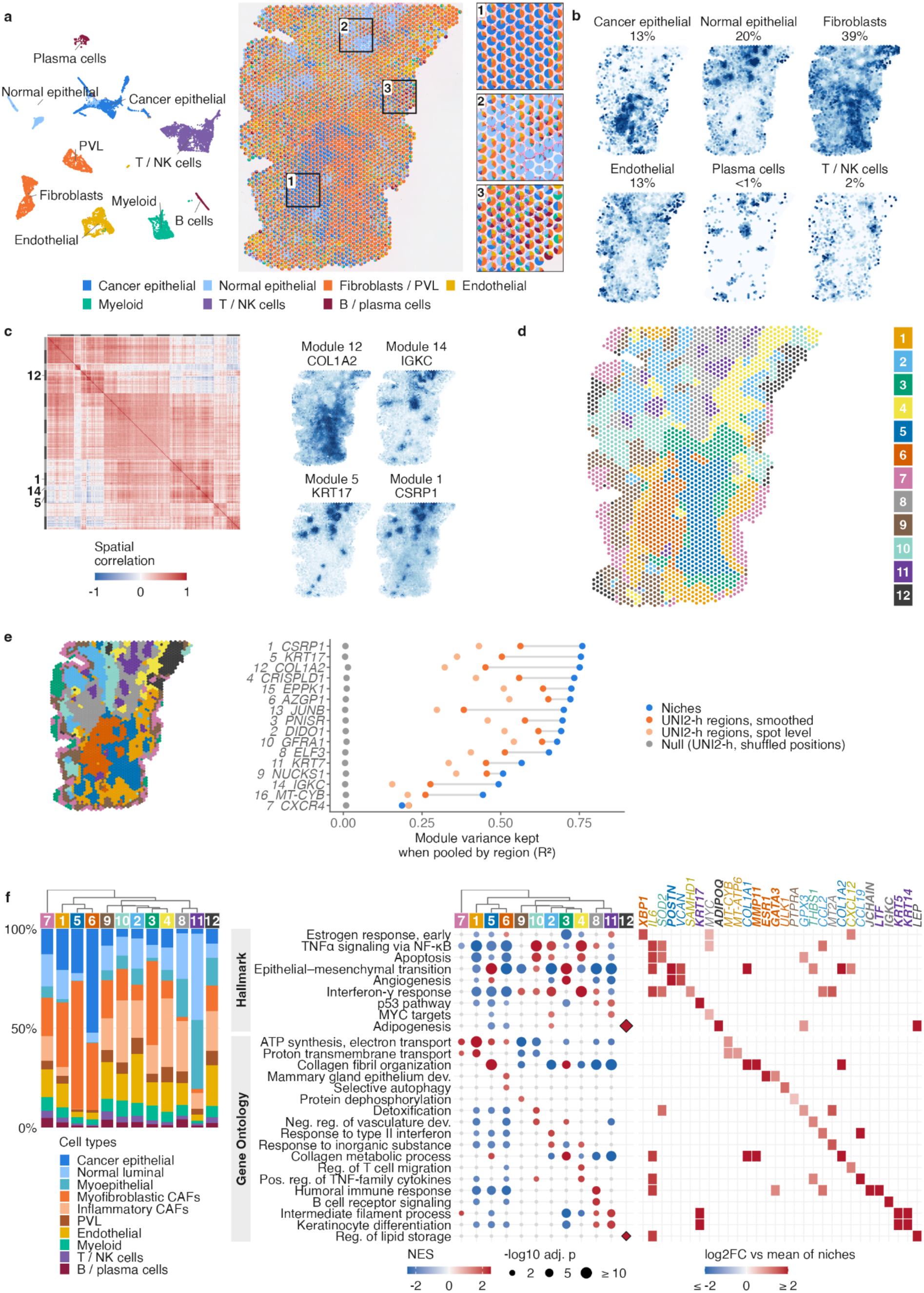
Transcriptome-defined spatial niches in an HR+ invasive ductal carcinoma. **(a)** Left: UMAP showing major cell types in the single-cell RNA-seq reference (12,259 cells from eight HR+ tumors). Middle: cell-type proportions per Visium spot, colored by lineage group. Right: enlarged views of the three boxed areas. **(b)** Estimated proportions of six lineage groups per spot; percentages indicate each group’s mean proportion across spots. **(c)** Left: heatmap of spatial co-expression modules, showing the 30 genes most correlated with each module. Right: spatial maps of four module scores with their top genes. **(d)** The 12 resulting spatial niches. **(e)** Left: twelve regions from k-means clustering of spatially smoothed UNI2-h H&E embeddings, each colored as the niche it overlaps most. Right: fraction of each module score’s variance retained when spots are pooled by region (*R*^2^) for niches, smoothed and spot-level UNI2-h regions, and a null partition; modules are labeled by number and top gene. **(f)** Left: mean cell-type composition of each niche. Middle: gene set enrichment per niche, showing the two Hallmark and the two Gene Ontology biological process gene sets with the highest NES in each niche (adjusted P < 0.05); gray dots are not significant. Right: selected genes of each gene set. Gene names are colored by the niche in which the gene is most enriched (highest t statistic), and tiles show the log_2_FC in that niche relative to the mean of niches 1–11. Genes in bold are discussed in the text for the niches. Niches 1–11 in f are ordered by hierarchical clustering of pseudobulk expression, followed by niche 12. Diamonds = pooled counts analysis (see **Methods**). *FC, fold change; PVL, perivascular-like cell; dev., development; neg., negative; pos., positive; reg., regulation*.

We identified 1,237 spatially variable genes with binSpect() [19] (adjusted P < 10^−4^ and score > 2,000), which spatial co-expression analysis grouped into 16 modules (**Fig. 2c; Supp. Fig. 2a**). These modules corresponded to known tissue programs in breast cancer, including collagen-rich extracellular matrix (ECM) (module 12: COL1A2, COL3A1), basal keratins (module 5: KRT5, KRT17), luminal secretory programs (module 6: AZGP1, XBP1), plasma-cell immunoglobulins (module 14: IGKC, JCHAIN), and lymphoid chemokine signaling (module 7: CXCR4, IL7R). Grouping spots by their expression of module genes, followed by clustering the composition of these groups in each spot’s neighborhood, yielded 12 spatial niches (116–344 spots each) that formed contiguous territories rather than scattered spots (**Fig. 2d; Supp. Fig. 2a, b**). On average, 76% of a spot’s neighbors belonged to the same niche, compared with 9% expected under random labeling. Niche 12, located along the tissue margin, had the lowest RNA content (median ∼160 counts per spot). It covered most of the adipose tissue as indicated by the 18-fold higher fraction of three adipocyte genes (ADIPOQ, PLIN1, and PLIN4) compared to other niches **(Supp. Fig. 2c)**. Overall, and since LMD collects tissue regions, this contiguity makes the niches suitable as dissection targets.

We next asked whether the hematoxylin and eosin (H&E) image, which is routinely available and has previously been used to guide LMD [14,20,21], could recapitulate the information captured by the transcriptome-defined niches. We embedded H&E tiles (∼110 µm) centered on each Visium spot with the pathology foundation model UNI2-h [22] and clustered the embeddings into 12 regions, both at the spot level and after spatial smoothing across neighboring spots to obtain contiguous regions comparable to the niches. As a null model, the embeddings were assigned to shuffled spot positions before smoothing. H&E-derived regions overlapped only weakly with the niches (adjusted Rand index 0.11 for spot-level and 0.19 for smoothed regions) (**Fig. 2e; Supp. Fig. 2d)**. Because LMD pools all tissue within a region into a single sample, we quantified how much of each module’s spot-to-spot variation is retained after pooling by region (*R*², **Fig. 2e**). Niches retained a median of 69% of module variance, compared with 51% for smoothed H&E regions, 38% for spot-level H&E regions, and less than 1% for the null, and outperformed smoothed H&E regions for 15 of 16 modules (**Fig. 2e**). Thus, while spatial smoothing makes morphology features more informative, H&E-derived regions could not replace transcriptome-defined niches for capturing the molecular organization of this tumor.

Finally, we characterized the biology of each niche by combining pseudobulk expression, cell-type composition, and gene set enrichment of Hallmark [23] and Gene Ontology biological process gene sets [24] (**Fig. 2f**). The niches resolved clearly distinct microenvironments that reflect known features of HR+ breast cancer. In the lower center of the section, niche 6 contained the highest fraction of cancer epithelial cells (52%) and the strongest luminal program (ESR1, GATA3, XBP1), with enrichment of mammary gland epithelium development (normalized enrichment score [NES] 1.90) and early estrogen response (NES 1.46), marking the HR-driven tumor compartment. These tumor cells were intermixed with myofibroblastic CAFs (34%) expressing MMP11 and POSTN, and were bordered by niches 3 and 5, which were dominated by myofibroblastic CAFs (42% and 65%), expressed high levels of collagens, and showed the strongest enrichment for epithelial–mesenchymal transition (EMT) (NES 3.07 and 2.76), consistent with desmoplastic stroma surrounding the tumor. In contrast, the upper part of the section was dominated by inflammatory niches: niches 4 and 10 were rich in inflammatory CAFs (35% and 31%) and enriched for TNFα/NF-κB signaling (NES 2.44 and 2.89) and interferon-γ response (NES 2.90 and 1.82), whereas niche 2 combined the highest fraction of vascular endothelial cells (19%) with interferon-γ response (NES 2.27). Interspersed within these regions, niches 8 and 11 expressed high levels of basal keratins (KRT5, KRT14, KRT17) and lactoferrin (LTF) and had the largest myoepithelial and normal luminal fractions, consistent with ducts that retain a myoepithelial layer; niche 8 additionally expressed plasma-cell transcripts (IGKC, JCHAIN) and was enriched for humoral immune response (NES 2.41). Because of its low RNA content, niche 12 was tested on its pooled counts; it was most enriched for adipogenesis (NES 2.70) and regulation of lipid storage (NES 2.49) **(Fig. 2f)**. Thus, a single biopsy section contained tumor, desmoplastic, inflammatory, ductal niches, and adipose tissue in proximity. Many of these processes, such as ECM deposition, secretion, and cytokine signaling, are carried out and regulated at the protein level and are not directly measured by RNA, which motivates profiling the proteome of these same niches.

### Serial sample registration and LMD polygon capture validations

The transcriptome-defined niches resolved tumor, desmoplastic, inflammatory and ductal microenvironments within a single biopsy section (**Fig. 2**). These tissue structures are known to be associated with breast cancer progression and thus it would be informative to explore their associated proteomes. However, Visium profiling consumes the section it measures and does not provide identified niches in a format that a laser can cut. Thus, profiling the niche proteomes requires a workflow that converts spatial niches into cuttable regions, transfers them onto a serial section, and then imports them into the LMD system (**Fig. 3a**). Here, we sought to implement each of these computational steps with functions in Giotto Suite [19,25], so that the workflow connects the spatial transcriptomics analysis directly to standard LMD hardware.

**Figure 3.**
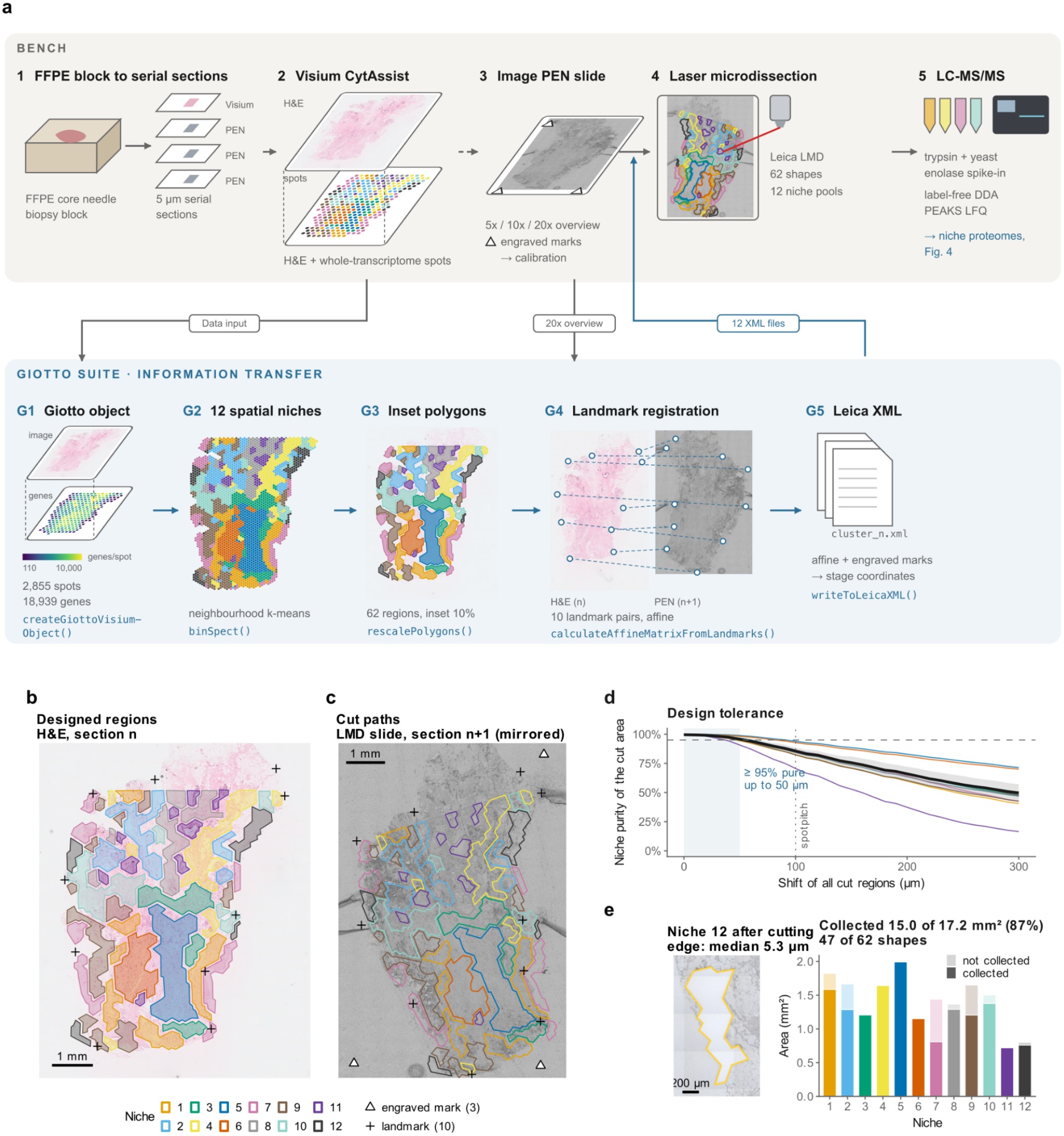
Information transfer and image registration workflow. **(a)** Workflow for transferring niche information from the Visium section (section *n*) to the serial section used for LMD (section *n*+1). Top, bench steps; bottom, computational Giotto Suite steps and functions used. **(b)** Niche regions designed on the H&E image of section *n*. **(c)** The same regions as in **b** as laser-cut paths on the PEN slide of section *n*+1, mirrored to match **b**. **(d)** Niche purity of the cut area (fraction of the area belonging to the region’s niche) when all regions are shifted together. Black line and gray band, mean and range over 24 shift directions; colored lines, individual niches. **(e)** Left, a niche 12 region after cutting, with its designed outline. Right, designed area per niche, collected and not collected.

We first converted the niches into polygons for laser cutting (**Fig. 3b**). Individual polygons were designed to balance spatial purity against laser cutability across serial tissue sections. In earlier iterations, polygons that followed precise niche boundaries produced small fragments that were ablated by the laser rather than collected, whereas aggressive merging of neighboring spots resulted in ≤ 8 broad niches and lost biologically distinct regions. The final design comprised 62 polygons across the 12 niches, forming niche territories rather than scattered spots. Niche fragments containing fewer than 10 spots were omitted, and all polygons were inset by approximately 10%, leaving gaps of at least 45 µm between neighboring polygons as a buffer for registration and section-to-section error. Of the spots enclosed by the final 62 polygons, 99.7% belonged to the target niche.

To transfer the polygons onto the serial section, we registered the Visium image to the 20× magnification image of the polyethylene naphthalate (PEN)-membrane slide used for LMD (**Fig. 3c; Supp. Fig. 3a, b**). Ten landmark pairs were selected based on tissue morphology using the interactiveLandmarkSelection() tool. Next, we used calculateAffineMatrixFromLandmarks() to calculate the affine transformation that was applied to all polygons. The transformation included a mirror inversion of the polygons to account for the LMD microscope stage positioning, where slides are placed tissue-side down to allow collection by gravity (**Fig. 3c**). Next, the three laser-engraved fiducial marks on the PEN membrane were located independently at 5×, 10×, and 20× magnification agreed within 2.6–3.6 µm root mean square (RMS), indicating that the calibration between image and stage added little positional error (**Supp. Fig. 3c**). We used these marks to write the transformed polygons into niche-specific XML files with writeToLeicaXML(), which were imported into the LMD software and aligned to the tissue section (**Supp. Fig. 3d**).

We next asked how much positional error the polygon design can tolerate before the microdissected tissue no longer represents its niche. Shifting all polygons together on the Visium section showed that the cut area remained at least 95% pure, up to a shift of 50 µm, and was still 85% pure at a shift equal to the Visium spot pitch (100 µm) (**Fig. 3d**). The physical steps of the workflow, the fiducial calibration (2.6–3.6 µm) and the laser cut itself (see below), were an order of magnitude below this tolerance, so the accuracy of the section-to-section registration is the main factor that determines niche purity.

Polygons were then individually microdissected and pooled by niche. To assess the accuracy of the laser cut, we imaged the slide after microdissection of niche 12 and compared the cut edges with the designed polygons (**Fig. 3e**, left; **Supp. Fig. 3e, f**; **Supp. Fig. 4**). The median offset between the cut edge and the designed boundary was 5.3 µm, with 98% of edge points within 20 µm. This offset is close to the resolution of the post-cut image (3.5 µm per pixel) and to the ∼4 µm laser path, and an order of magnitude smaller than a Visium spot (55 µm). Across all niches, 47 of the 62 designed polygons were collected, corresponding to 87% of the designed area (15.0 mm^2^ of 17.2 mm^2^), and the designed area was collected completely in five niches (**Fig. 3e**, right; **Supp. Table 1**). Regardless of landmark and fiducial alignment, serial tissue sections can differ, especially around the tissue edge, and polygons without visible tissue on the serial section were omitted at the LMD operator’s discretion; for example, the uncollected polygon of niche 12 corresponded to a region beyond the tissue section (**Supp. Fig. 4**).

Together, these results show that transcriptome-defined niches can be converted into cuttable polygons, transferred onto a serial section, and microdissected with a workflow that uses established Giotto Suite functions and standard LMD hardware. Errors introduced by calibration and laser cutting were small relative to the design tolerance, and most of the designed tissue area was recovered, resulting in 12 spatially defined and niche-specific samples that can be used in downstream assays.

### Niche proteomes recapitulate the transcriptomic architecture

The registration and microdissection workflow converted the transcriptome-defined niches into one tissue sample per niche from a single serial section (**Fig. 3**). With these samples, we could now start exploring the associated proteomes of the niches and how they reflect the transcriptomic-based architecture (**Fig. 2**). The microdissected tissue of each niche was digested with trypsin/Lys-C, spiked with *Saccharomyces cerevisiae* (yeast) enolase (ENO1) in proportion to the collected tissue volume to allow comparisons between niches of different size, and analyzed by label-free data-dependent LC-MS/MS (**Fig. 4**). Because each niche sample contained only 0.7–2.0 mm^2^ of a 5 µm section, this analysis also tested whether niche-level proteomics is feasible with the limited material of a single core needle biopsy section.

**Figure 4.**
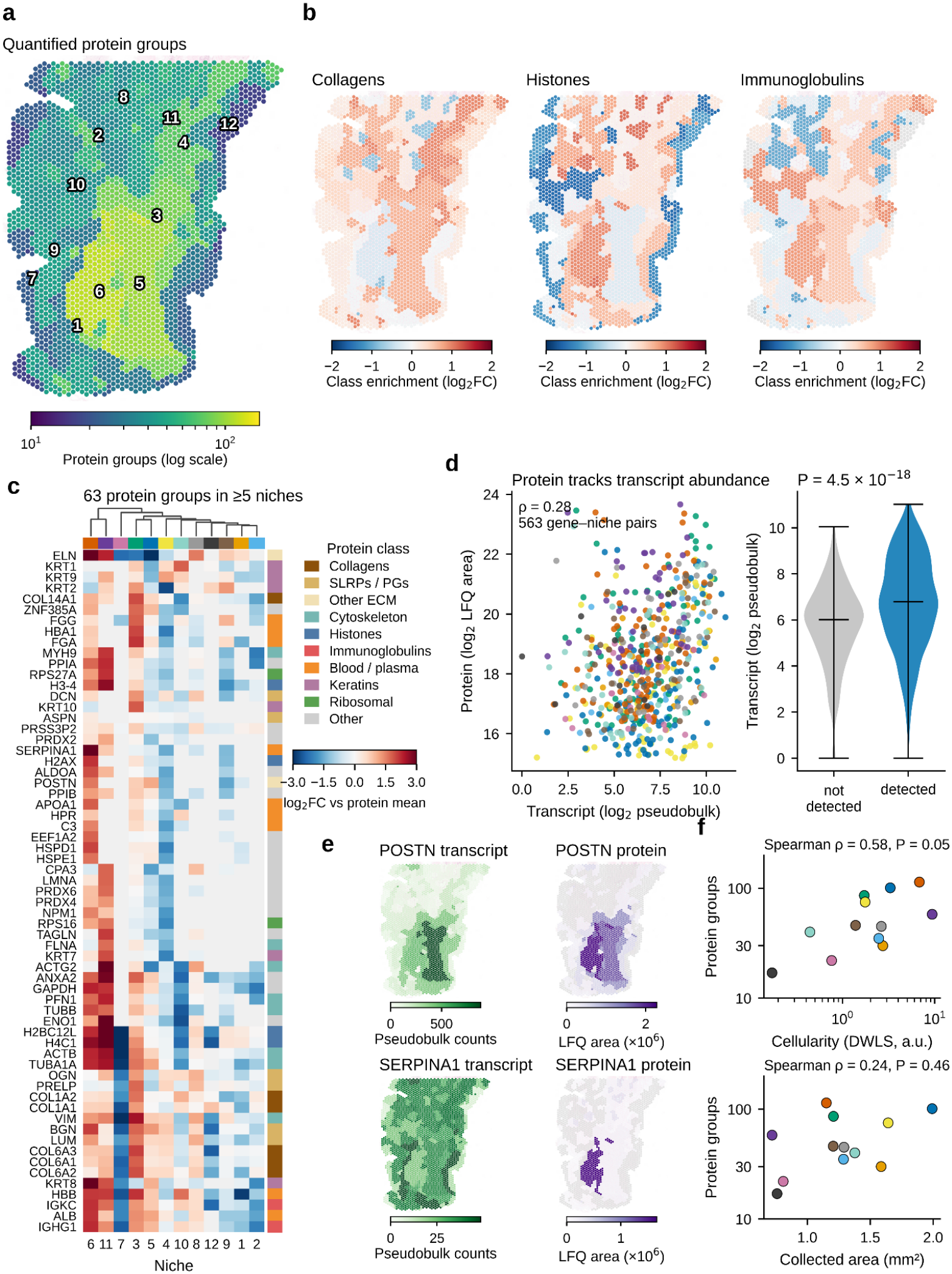
Niche proteomes mapped back onto the tissue. **(a)** Quantified protein groups per niche (log scale). **(b)** Class enrichment of collagens, histones, and immunoglobulins: mean log_2_FC of each class’s member proteins relative to the niche’s overall protein level (gray, fewer than two members detected). **(c)** Proteins quantified in ≥ 5 niches (log_2_FC relative to each protein’s mean across niches; gray, not detected; right-hand bar, protein class); niches and proteins are ordered by average-linkage hierarchical clustering of log_2_FC values (Euclidean distance; not-detected values set to 0). **(d)** Transcript versus protein abundance for co-detected pairs (left) and transcript levels of detected versus undetected proteins (right; Mann-Whitney U test). **(e)** POSTN and SERPINA1 transcript and protein comparison. **(f)** Identified protein groups versus transcriptome-estimated DWLS deconvolution cellularity (top; *2., arbitrary units*) and collected tissue area (bottom).

Of the 62 designed polygons, 47 polygons were microdissected, yielding 7.2 × 10^5^ µm^2^ to 2.0 × 10^6^ µm^2^ of total collected tissue area per niche. The designed areas were collected in five total niches (3–6, 11), and 87% of the overall designed area was collected across all niches. Centrally located spatial niches 3, 5, and 6 yielded 86, 101, and 114 protein groups, respectively, whereas peripherally located niches 1, 7, and 12 yielded 30 or fewer protein groups each (**Supp. Fig. 3g; Supp. Table 2**).

We quantified 191 human proteins within 125 protein groups after filtering for common contaminants and performing yeast ENO1 normalization. Mapped back onto the tissue, proteomic depth followed the transcriptomic architecture (**Fig. 4a**). To characterize broad differences in niche proteomes, enrichment of collagens, histones, and immunoglobulins was calculated. Class enrichment was defined as the mean log_2_FC of each class’s member proteins relative to the niche’s overall protein level. Collagens were enriched in the central niches 3 and 5 as well as niches 2 and 4 and depleted in the highly cellular niches 6 and 11. Histones were enriched in these cellular niches 6 and 11, and depleted in the least cellular niches 7, 10, and 12. Immunoglobulins were most enriched in niches 6 and 10 and depleted in niche 2 (**Fig. 4b**). Plotting all proteins quantified in five or more niches revealed little consistent patterning in protein expression niche-to-niche (**Fig. 4c**).

Some individual niches showed consistent expression among proteins of the same classes. For example, niche 3 showed consistent enrichment of collagens, cytoskeleton, and small leucine-rich proteoglycans (SLRPs) and proteoglycans (PGs). However, different niches generally showed differing patterns in protein classes, indicating the proteome of each niche is distinct (**Fig. 4c**). Protein quantifications were weakly correlated with the abundance of the corresponding transcripts within the same niche. Transcript levels were slightly higher for proteins detected in a niche relative to undetected proteins (**Fig. 4d**). Within individual genes, RNA–protein correspondence varied substantially. For example, the gene *POSTN* showed highly correlated transcript and protein levels (Spearman ρ = 0.94, *P* = 0.0048), while *SERPINA1* transcripts and proteins were anti-correlated (Spearman ρ = −0.96, *P* = 0.00045) (**Fig. 4e)**. Broader characteristics of each niche showed a stronger relationship to the detection of more protein groups. The number of protein groups quantified in a niche was generally better predicted by transcriptome-estimated cellularity (Spearman ρ = 0.58, *P* = 0.05) than by total dissected area (Spearman ρ = 0.24, *P* = 0.46) (**Fig. 4f)**.

### Sensitivity analyses improve proteome depth within niches

To enhance proteome coverage, we performed additional proteomic sensitivity analyses of the spatial proteomic workflow. **Table 1** lists the samples with their respective shapes, areas, and approximate cell counts. The spatial proteomic sensitivity analysis was performed using a 5 µm serial section of the same tumor and was processed similarly to the previous experiment: the process is described in **Supplementary Information A**. Notably, this experiment did not include an internal standard protein, but increasing the total peptide injection amount resulted in more identified proteins. Samples A–D were rectangular LMD shapes with areas ranging from 1.25 × 10^5^ µm^2^ to 5.0 × 10^5^ µm^2^, while samples E–F were individual LMD polygons with areas ranging from 1.8 × 10^5^ µm^2^ to 3.6 × 10^5^ µm^2^. Proteins identified from microdissected samples A–D and polygons E–F are plotted against collected tissue areas (**Fig. 5a**) and approximate cell count (**Fig. 5b**). As shown by rectangular samples A–D, increasing collected tissue area or cell count is positively correlated with protein identifications. However, polygon samples E−F had collected tissue areas of 3.6 × 10^5^ µm^2^ and 1.8 × 10^5^ µm^2^, respectively, but yielded a similar number of total protein identifications. Meanwhile, rectangular samples A–B had the same collected tissue areas (5.0 × 10^5^ µm^2^), but there were ∼300 more protein identifications in Sample B. This discrepancy may be attributed to digestive enzyme inaccessibility in larger microdissected tissue pieces: the quantity of proteins/peptides released by digestive enzyme activity is correlated with the size of individual microdissected pieces, rather than the total volume microdissected. The effect of enzymatic digestion of microdissected tissue pieces was recently reported in the context of glycosaminoglycan spatial profiling [26].

**Figure 5.**
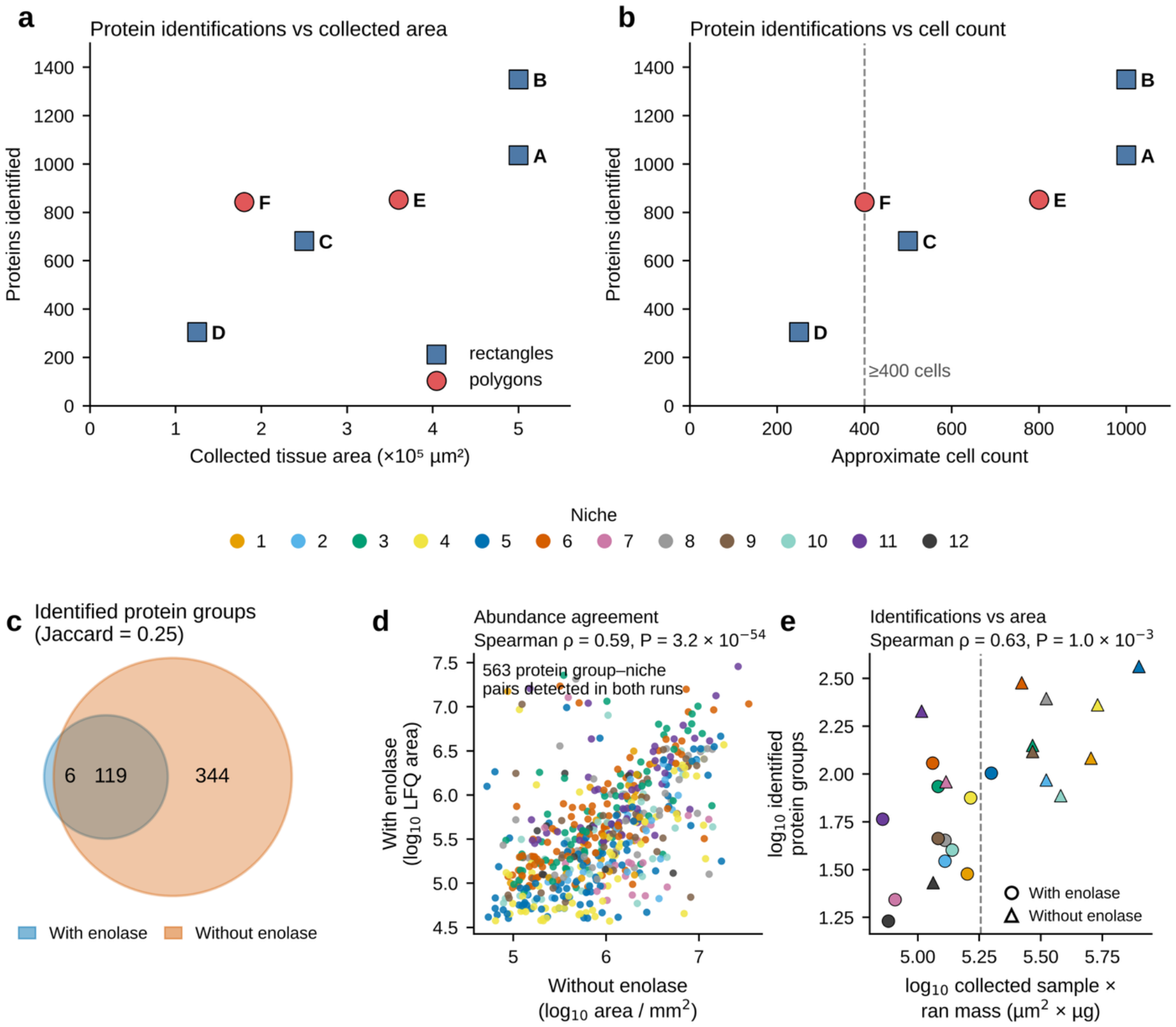
Protein identification comparisons between samples and experiments. **(a)** Protein identifications from microdissected samples A–F plotted against total collected LMD tissue areas. **(b)** Protein identifications from microdissected samples A–F plotted against cell count. **(c)** Comparison of identified protein groups in the original experiment (with yeast enolase) and the sensitivity experiment (without yeast enolase). **(d)** Correlation in protein abundance between experiments. **(e)** Protein identifications against total area collected, adjusted by protein mass used.

**Table 1.** Summary of LMD-proteomics sensitivity analysis.

| Sample | Shapes Collected | Area per Shape (µm<sup>2</sup>) | Total Area (µm<sup>2</sup>) | Total Volume (µm<sup>3</sup>) | Amount Injected for LC-MS/MS (ng) | All Proteins Identified |
|---|---|---|---|---|---|---|
| A | 2 | 2.5 × 10<sup>5</sup> | 5.0 × 10<sup>5</sup> | 2.50 × 10<sup>6</sup> | 500 | 1,036 |
| B | 4 | 1.25 × 10<sup>5</sup> | 5.0 × 10<sup>5</sup> | 2.50 × 10<sup>6</sup> | 500 | 1,350 |
| C | 2 | 1.25 × 10<sup>5</sup> | 2.5 × 10<sup>5</sup> | 1.25 × 10<sup>6</sup> | 250 | 681 |
| D | 1 | 1.25 × 10<sup>5</sup> | 1.25 × 10<sup>5</sup> | 6.25 × 10<sup>5</sup> | 125 | 305 |
| E | 1 | 3.6 × 10<sup>5</sup> | 3.6 × 10<sup>5</sup> | 1.80 × 10<sup>6</sup> | 360 | 853 |
| F | 1 | 1.8 × 10<sup>5</sup> | 1.8 × 10<sup>5</sup> | 9.0 × 10<sup>5</sup> | 180 | 843 |

Additionally, the collected tissue area of each sample in this experiment was below that of the original analysis; however, there were a greater number of proteins identified in each sample (A–F) compared to any individual run in the original analysis. Samples A–F were injected at 10 µL per sample, with protein amounts ranging from 125 ng to 500 ng. Meanwhile, in the original analysis, niche samples were normalized and injected at 100 ng per niche (2 µL, 50 ng/µL). The peptide concentrations varied between the two experiments, likely contributing to the protein identification discrepancies. Proteome depth was limited in the ENO1-normalized niche analysis due to injection volume limitations. The remaining unprocessed niche samples were processed without ENO1, and 2 µL of each niche (of varying concentrations) was loaded into the LC-MS/MS (**Supp. Table 3**). Increasing the amount of sample resulted in more identifications while recapitulating the original proteome, with the vast majority of protein groups from the original (with yeast enolase) run being identified in the sensitivity analysis (without yeast enolase) run **(Fig. 5c)**. Protein quantifications were similar between runs (Spearman ρ = 0.59, P = 3.2 × 10^−54^), with some differences likely due to differing normalization strategy and run-to-run variation **(Fig. 5d)**. The number of identifications increased as more samples were collected and used **(Fig. 5e)**.

## Methods

### Sample preparation and spatial transcriptomics

A de-identified FFPE human HR+ invasive ductal carcinoma tissue specimen from a 56-year-old female donor was obtained from Boston Medical Center. The embedded tissue block was serially sectioned into 5 µm sections onto Superfrost Plus and PEN-membrane slides for Visium and LMD, respectively (**Fig. 3a**). An FFPE section mounted on a Superfrost Plus slide was stained with H&E and imaged at 40× magnification. Spatial transcriptomics was performed using the same H&E-stained tissue section with Visium CytAssist FFPE profiling with probe hybridization (Human Probe Set v2.0) following the manufacturer’s protocol (**Fig. 3a**) [27]. Libraries were sequenced using NovaSeq (133.6 million reads; ∼52,000 reads per spot) and processed with Space Ranger (software v2.0.1), yielding 2,579 captured spots covered by the tissue section (median 2,184 genes per spot).

Additionally, a serial section mounted on a PEN-membrane slide remained unstained and was imaged at 5×, 10×, and 20× magnifications (Leica DFC7000 microscope camera), with three laser-engraved fiducials visible on the PEN membrane before imaging (**Fig. 3a**).

### Single-cell RNA-seq reference

The reference for deconvolution was built from a published breast cancer atlas [18] (GEO GSE176078), using the 38,241 cells of its 11 HR+ tumors and the genes also measured by Visium. The published annotations were kept, and 27 of the 29 minor cell types were combined into 15 cell types. Data were normalized and embedded using normalizeGiotto(), calculateHVF(), runPCA() (30 components), and runUMAP(), without batch correction. Tumor-specific effects were measured as the fraction of each non-cancer cell’s 30 nearest neighbors of the same cell type that came from the same tumor, relative to the fraction expected from the size of that tumor. Three of the four most separated tumors (CID4398, CID4040, and CID4535) were excluded to avoid batch effects; the fourth (CID4471) was retained because it provided most of the normal luminal (76%) and myoepithelial (92%) cells. A maximum of 300 cells per cell type and tumor were sampled, resulting in a broad representation of 12,259 cells from eight different tumors. The top 50 marker genes per cell type were identified using findMarkers_one_vs_all() (gini method), and their mean expression per cell type (565 genes) was used as the signature matrix (makeSignMatrixDWLS()).

### Niche definition

All spatial transcriptomics data was analyzed using Giotto Suite [19,25]. Spatial analysis was performed on 2,855 spots (55 µm per spot) selected with a tissue outline drawn manually in Giotto Suite; this outline retained 2,443 of the 2,579 spots called under tissue by Space Ranger and added 412 spots along the tissue margin that the automatic tissue detection of Space Ranger omitted. Genes detected in at least three spots, with at least 20 genes per spot, were retained for further analysis (**Supp. Fig. 1d**), followed by count normalization. Spatially variable genes were identified with the binSpect() algorithm (adjusted P < 0.0001 and score > 2,000) on a network of the six nearest neighbors of each spot, and the resulting 1,237 genes were grouped into 16 spatial co-expression modules. Module scores were calculated as the mean normalized expression of the genes in each module using createMetafeats(). Spots were then divided into 13 groups by the expression of module genes with kmeans(), and the composition of these groups in the neighborhood of each spot was clustered into 12 biological niches with kmeans(). Spatial coherence was measured as the fraction of each spot’s lattice neighbors that belong to the same niche.

### Cell-type deconvolution

The cell-type composition of each spot was estimated by DWLS deconvolution using runDWLSDeconv() [17] with the signature matrix obtained from the single cell RNA-seq data and described above. Estimated proportions were compared with the mean expression of canonical markers of each cell type across spots (Spearman correlation). For visualization, cell types were combined into lineage groups: fibroblasts (myofibroblastic and inflammatory CAFs), cancer, normal epithelial (luminal and myoepithelial), endothelial (vascular and lymphatic), myeloid (macrophages, monocytes, and dendritic cells), and T/NK cells (CD4+ T, CD8+ T, and NK cells). The single-cell reference contains no adipocytes, so deconvolution did not assign adipose tissue. Three established adipocyte genes, ADIPOQ, PLIN1, and PLIN4, were used to detect adipose tissue. The summed counts of these genes and the total counts of each spot were averaged with neighboring spots, and their ratio is shown per 10,000 counts (**Supp. Fig. 2c**); for each niche, the ratio was calculated from the summed counts of its spots.

### H&E-derived regions

H&E tiles of ∼110 µm around each spot were embedded with the pathology foundation model UNI2-h [22] using calculateImageEmbedding(). The embeddings were then reduced to 30 principal components with runPCA() and clustered into 12 regions with doKmeans(), either per spot or after averaging the components of each spot with its nearest neighbors. As a null model, the embeddings were assigned to shuffled spot positions before averaging. Agreement with the niches was measured with the adjusted Rand index. To quantify the molecular information retained when the tissue within a region is pooled, we calculated the fraction of the variance of each module score explained by the regions (*R*^2^, between-region sum of squares divided by the total sum of squares).

### Niche expression and gene set enrichment

Raw counts were summed per niche and converted to log_2_ counts per million, and fold changes were calculated relative to the mean of niches 1–11. Niche 12 was left out of the niche ordering and of the per-spot test because of its low counts (median of 163 UMI per spot, compared with 2,725 across all spots). Niches 1–11 were ordered by hierarchical clustering of the 2,000 most variable genes detected in at least 10% of spots.

Because sequencing depth (**Supp. Fig. 1e**) and background signal differed between niches, we estimated the background of each spot as the fraction of its counts from 839 genes that are not expressed in breast tissue (detected in fewer than 10 of the 100,064 cells of the atlas), averaged with its nearest neighbors. For 6,349 genes detected in at least 5% of spots and above background, the fraction of counts in each niche was compared with all other spots using a linear model with the background fraction as a covariate. Genes were ranked by their t statistic and tested for enrichment of Hallmark [23] and Gene Ontology biological process [24,28] gene sets (MSigDB v2023.2) using fgseaMultilevel() [29], with Benjamini–Hochberg correction within each niche. **Fig. 2f** shows the two gene sets per collection with the highest NES in each niche (adjusted P < 0.05); for Gene Ontology, only terms of 20–200 genes were considered, terms sharing more than one third of their genes with a selected term were not repeated, and terms related to endoderm, cartilage, and organ regeneration were omitted. Because all spots come from a single section, P values were used to rank gene sets within this sample.

Niche 12 was tested on its pooled counts: the counts of its spots were summed and compared with the summed counts of all other spots. The expected count of each gene was its share of the counts in the other spots, mixed with an equal share for every gene so that the 839 silent genes made up the same fraction of the expected counts as of the counts in niche 12. Genes with an expected count of at least 0.3 (18,240 genes) were scored with the mid-P value of their observed count under a Poisson distribution, converted to a z score, and gene sets were tested with fgseaMultilevel() as above. Because this comparison has no replicates, we repeated it on counts drawn 20 times from the expected profile, that is, without biology: it called 0–13 of the 50 Hallmark sets (highest NES 1.97) and 0–4 Gene Ontology terms (highest NES 2.18 among terms of 20–200 genes). In 20 areas of other niches thinned to the counts of niche 12, Hallmark adipogenesis reached at most an NES of 1.42.

### Polygon design, registration, and calibration

In accordance with the 12 spatial niches, 62 individual polygons were drawn interactively on the Visium image using plotInteractivePolygons() (**Fig. 3b**). The mapped polygons guided the LMD for the collection of each spatial niche, resulting in spatially resolved proteomics. All polygons were inset by ∼10% using rescalePolygons(), leaving at least 45 µm gaps between each bordering polygon (**Fig. 3c**). Fragmented niches—regions containing < 10 spots—were omitted to prevent tissue ablation within small niche areas, with at most one contaminating spot tolerated. Using 10 paired landmarks between the Visium image and the LMD image, we used interactiveLandmarkSelection() to define the affine transformation information and calculateAffineMatrixFromLandmarks() to apply the affine transformation to all polygons. Next, the three laser-engraved fiducial markers were used to write the transformed polygons into niche-specific XML files using writeToLeicaXML() for LMD import. Calibration reproducibility was assessed by a similarity fit between fiducials located independently in the 5×, 10×, and 20× magnification LMD images (**Supp. Fig. 3c**). Polygon purity and coverage were computed by point-in-polygon tests of spot centers.

### Laser microdissection and proteomic processing

Polygon microdissection was performed using the serial 5 µm FFPE tissue slice mounted onto a 4 µm PEN-membrane slide. Prior to microdissection, the tissue was deparaffinized and rehydrated through a series of xylene and graded ethanol washes, respectively. The slide was subjected to antigen retrieval (10 mM Tris-HCl, pH 8.0, 95 °C, 10 min), cooled to room temperature, and dried at 37 °C. In **Figure 3a**, polygons were imported as niche-specific XML files with fiducial alignment, according to the manufacturer’s instructions [30], and microdissected on a Leica LMD6 system (software v8.5) at 20× magnification (power 50, aperture 1, speed 30). Tissue sections per spatial niche were collected into the caps of pre-treated tubes containing 60 µL of water and then sequentially washed with 100% methanol, 100% acetonitrile (ACN), and water to minimize keratin and polymer contamination. Polygons within each niche were collected in the same tube, and 47 of 62 polygons were collected over two sessions (**Fig. 3e; Supp. Table 1)**. Collection tubes were spun down at 10,000 × g for 2 min to transfer the water and the microdissected polygons to the base of the tubes. Samples were stored at −80 °C until sample preparation for LC-MS/MS analysis.

To account for volumetric differences between collected niches, 16 ng of yeast ENO1 was added per µg of estimated protein [31]. By tying the quantity of yeast ENO1 to the collected tissue volume per niche, quantification of proteins and cellularity between niches was possible. Assuming the protein mass per volume of a mammalian cell to be 0.2 g/mL (BioNumbers ID 105938) [32], we calculated the average cellular protein concentration to be 2 × 10^−7^ µg/µm^3^. The approximate protein amount (area × 5 µm × 2 × 10^−7^ µg/µm^3^) is shown in **Supp. Table 2**. Proteins were extracted by incubation in 50 mM ammonium bicarbonate (65 °C, 60 min) and 12% (v/v) ACN (75 °C, 60 min). Samples were reduced in 5 mM dithiothreitol (60 °C, 30 min) and alkylated in 10 mM iodoacetamide (20 °C, 30 min) in the dark, followed by enzymatic digestion with trypsin/Lys-C (1:50, 37 °C, 12 h). Digestion was terminated in 1% (v/v) trifluoroacetic acid and dried by vacuum centrifugation. Peptides were then desalted using Pierce™ C18 Spin Columns (Thermo Fisher Scientific #89870) in accordance with the manufacturer’s recommendations [33]. Eluted peptides were dried by vacuum centrifugation and stored at −20 °C until needed.

### Mass spectrometry and data analysis

Desalted peptides were reconstituted in mobile phase A (2% ACN/0.1% formic acid [FA]) and analyzed using LC-MS/MS (**Fig. 3a**). As an internal quality control, 50 fmol of Pierce™ Retention Time Calibration Mixture (Thermo Fisher Scientific #88321) was added just before analysis to capture LC-MS/MS variation. Samples were injected at 100 ng per niche (2 µL, 50 ng/µL), and peptide separation was performed using an Easy-nLC 1200 equipped with a 3 μm particle Acclaim PepMap 100 C18 column (20 mm × 75 μm) as the precolumn (trap column) and a 2 μm particle EASY-Spray (50 cm × 75 μm) as the analytical column (Thermo Fisher Scientific). Samples were loaded onto the reverse-phase nano trap column and separated using the EASY-Spray analytical column with a gradient of 2–30% over 87 min, then 30–60% over 8 min of mobile phase B (80% ACN/0.1% FA) at a flow rate of 250 nL/min. Mass spectrometry (MS) was performed using a Thermo Fisher Scientific Orbitrap Exploris 480 instrument set in positive ion mode with a spray voltage of 2.5 kV and a capillary temperature set to 275 °C. Data acquisition was performed using the label-free data-dependent acquisition (DDA) mode. Precursor scans were acquired at a resolution of 60,000 full width at half maximum (FWHM) with a maximum injection time of 25 ms, and the top 20 most abundant ions with charge states 2–6 were selected for fragmentation by higher-energy collisional dissociation (HCD) and were further analyzed at a resolution of 15,000 FWHM with a maximum injection time of 60 ms.

Raw data were analyzed using PEAKS Studio (software v13.1; Bioinformatics Solutions Inc.) [34]. The UniProt database (2026 release, UP000005640_9606) was utilized as the reference proteome [35]. The search parameters consisted of trypsin/Lys-C as the enzyme with semi-specific digest mode with a maximum of two missed cleavages per peptide; the error tolerances were set to 10 ppm for the precursor mass and 0.02 Da for the fragment ions. Post-translational modifications (PTMs) were set as follows: carbamidomethylation as a fixed modification, with hydroxylation of proline and lysine, deamidation of asparagine and glutamine, oxidation of methionine, N-acetylhexosamine (HexNAc), and HexNAc and hexose (HexNAcHex) as variable modifications. Proteins with at least one peptide were used, with a peptide-level false discovery rate (FDR) of 1%. After normalization to yeast ENO1 and removal of in-house-generated common contaminants, 191 human proteins remained.

### Integration and statistics

Proteins were matched to Visium probes by gene symbol. RNA-protein agreement was assessed by Spearman correlation of niche-level pseudobulk transcript and label-free quantification (LFQ) protein abundance. Additionally, a Mann-Whitney U test was used to compare transcript levels of detected and undetected proteins. For display, niche-level values were painted onto Visium spots (**Supp. Fig. 3a**), and LMD images were converted to grayscale (**Supp. Fig. 3b**). Polygon design areas were retrieved from the XML shape import files and collected polygon areas were noted from the LMD system software log (**Supp. Table 1**). Analyses were performed using R (Giotto Suite) and Python.

## Discussion and conclusions

We described a novel and fully integrated approach for unbiased spatial proteomics with transcriptome-directed regional targeting. Further optimization of this approach regarding potential sources of variability and possible data stabilization strategies is summarized in **Table 2**.

**Table 2.**
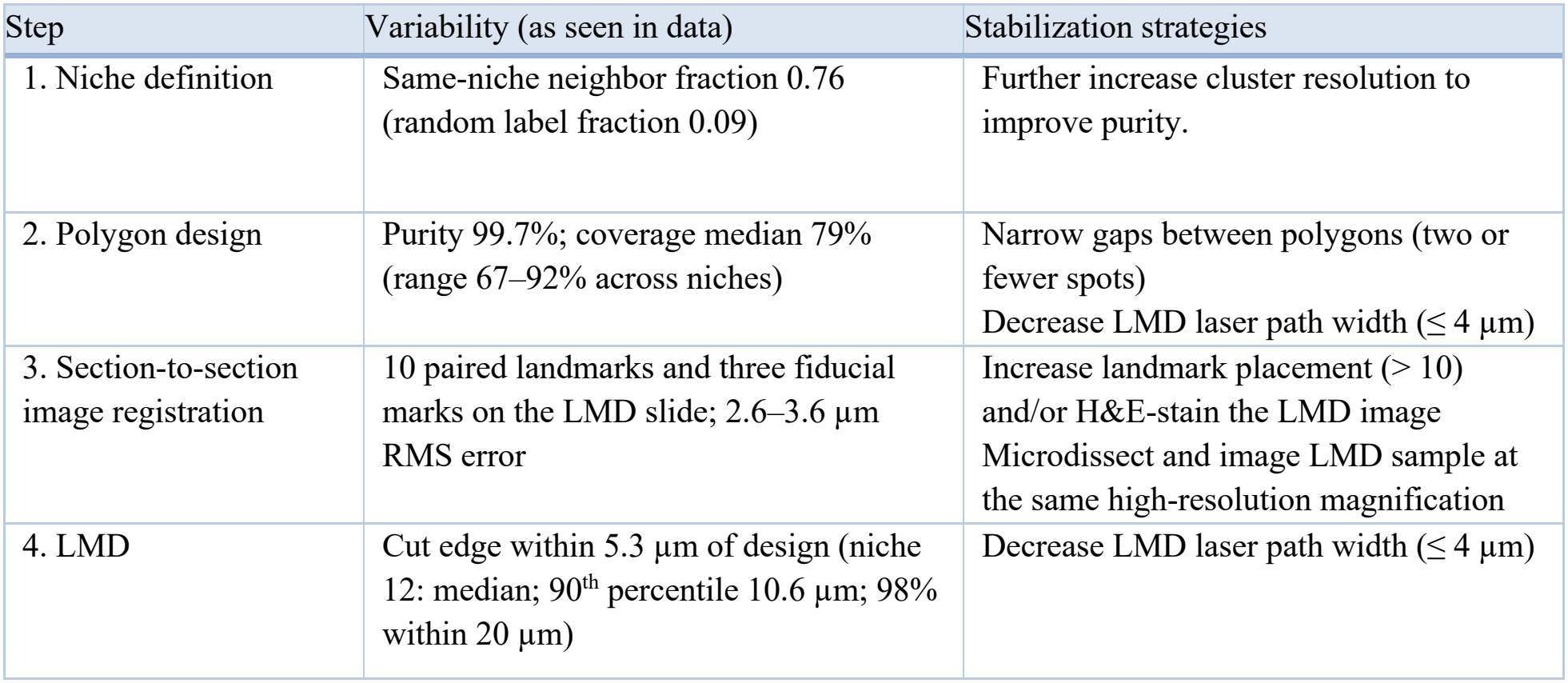
Method variability and stabilization strategies.

| Step | Variability (as seen in data) | Stabilization strategies |
|---|---|---|
| 1. Niche definition | Same-niche neighbor fraction 0.76 (random label fraction 0.09) | Further increase cluster resolution to improve purity. |
| 2. Polygon design | Purity 99.7%; coverage median 79% (range 67–92% across niches) | Narrow gaps between polygons (two or fewer spots)<br>Decrease LMD laser path width (≤ 4 µm) |
| 3. Section-to-section image registration | 10 paired landmarks and three fiducial marks on the LMD slide; 2.6–3.6 µm RMS error | Increase landmark placement (> 10) and/or H&E-stain the LMD image<br>Microdissect and image LMD sample at the same high-resolution magnification |
| 4. LMD | Cut edge within 5.3 µm of design (niche 12: median; 90<sup>th</sup> percentile 10.6 µm; 98% within 20 µm) | Decrease LMD laser path width (≤ 4 µm) |

We demonstrated that transcriptome-defined niches can be converted into LMD-compatible shapes, registered onto a serial tissue section, and used to guide the collection of niche-resolved proteomes from a single FFPE breast tumor sample. Visium CytAssist profiling resolved 12 spatially contiguous niches, which were segmented into 62 pure but deliberately incomplete polygons (99.7% purity). Of these, 47 polygons were microdissected (87% of the designed area was collected) and every niche yielded a quantifiable proteome (**Supp. Fig. 3g**). Together, this method offered three unique contributions: converting niches into calibrated LMD shapes, characterizing registration and calibration across serial sections, and integrating spatially resolved transcriptomic and proteomic measurements.

Agreement between the two modalities was heterogeneous. Across 563 gene–niche pairs, protein abundance was only weakly correlated with transcript abundance (Spearman ρ = 0.28), although overall transcript levels were higher for proteins that were detected than for those that were not (**Fig. 4d**). This is consistent with the established notion that RNA levels pertain to only a fraction of the information necessary for protein function and abundance: differences in translation, turnover, and localization can differ spatially and temporally [4–6]. At the gene level, agreement varied widely: *POSTN*, a secreted matricellular protein deposited near its site of synthesis, was highly concordant (ρ = 0.94), whereas *SERPINA1* was anti-correlated (ρ = −0.96) (**Fig. 4e**). Importantly, these discordances are the rationale for spatial proteomics rather than a failure of the framework: protein-level information that transcript-based niche definition cannot predict is what a transcriptome-guided design can reveal. By contrast, class-level patterns tracked the transcriptomic architecture more closely. Histone enrichment followed the cellular niches, and the number of protein groups per niche tracked transcriptome-estimated cellularity better than collected area (**Fig. 4f**).

Our approach differs from multiplexed immunostaining-guided DVP in defining regions of interest (ROIs). DVP couples high-resolution multiplexed imaging with artificial intelligence (AI)-based single-cell segmentation and phenotype classification, followed by automated LMD of selected cells and ultra-low-input MS [12,13]. Multiplexed imaging platforms like imaging mass cytometry provide the protein-level phenotyping that underlies clinical samples [1,7]. In DVP, the stained section is subsequently microdissected, so no cross-section registration is required, and single-cell or single-cell-type resolution is achievable. Selection is, however, limited to the antibody panel: cells or states without markers cannot be targeted, and antibody labeling and staining chemistry may perturb the proteome that is subsequently measured. In contrast, transcriptome-directed targeting was unbiased in both ROI definition and proteome readout. Niches are defined from thousands of genes without a predefined marker panel and can capture molecular states that are not obvious from morphology or a chosen set of antibodies. The cost of this breadth was resolution and fidelity. For example, each Visium spot (55 µm) spans multiple cells, niches, and multicellular territories rather than cell types, and transferring them across sections introduces polygon borders at the expense of coverage. Whereas DVP is best suited to asking what distinguishes a defined cell population, transcriptome-guided LMD is better suited to asking which proteomes correspond to unbiased regions of molecular heterogeneity. The two approaches are therefore complementary. Transcriptome-defined niches could nominate regions that are then profiled with multiplexed imaging on adjacent sections to guide cell-type-specific dissection within a niche, and spatial multi-omic assays that co-map RNA and protein on the same section may reduce the need for cross-section registration altogether [1,36].

Proteome depth in the original analysis was limited, in part, by the low injection volume and the small tissue areas collected from peripheral niches. The sensitivity analysis shows this depth can be increased substantially (305–1,350 proteins from 250–1,000 cells) while recapitulating most of the original protein groups (**Fig. 5c**). It also showed that the size of individual dissected pieces affects identification: samples A and B had identical total areas but differed by approximately 300 identifications, consistent with the dependence of digestion efficiency on piece size reported for LMD-based glycosaminoglycan profiling [26]. This has direct design implications, as polygon shapes and sizes, and not only total area, should be considered when planning collections. Serial calibrations and AI automation could be refined for future experiments. In addition to landmark calibration, H&E staining of the LMD tissue slide could assist in serial tissue alignment. Automated, AI-assisted landmark detection and polygon placement could also reduce operator-dependent variability, such as the discretionary omission of polygons lacking visible tissue near the tissue edge (**Supp. Fig. 4**).

This study was conducted using a single tumor sample, serial sections, and one tissue section per modality; therefore, the biological conclusions of this work are limited. Without biological or technical replicates, the RNA–protein relationships reported here are preliminary, and future studies across multiple tumors will be needed to determine which protein classes are reliably predicted by transcriptome-defined niches. This practical framework integrates established experimental platforms with technical and computational workflows across multiple modalities. The implementation of this framework in laboratories with access to transcriptomics, LMD, and LC-MS/MS advances spatially directed proteomics in a manner complementary to DVP and other antibody-based approaches.

## Supplementary Information

**Supplementary Figure 1.**
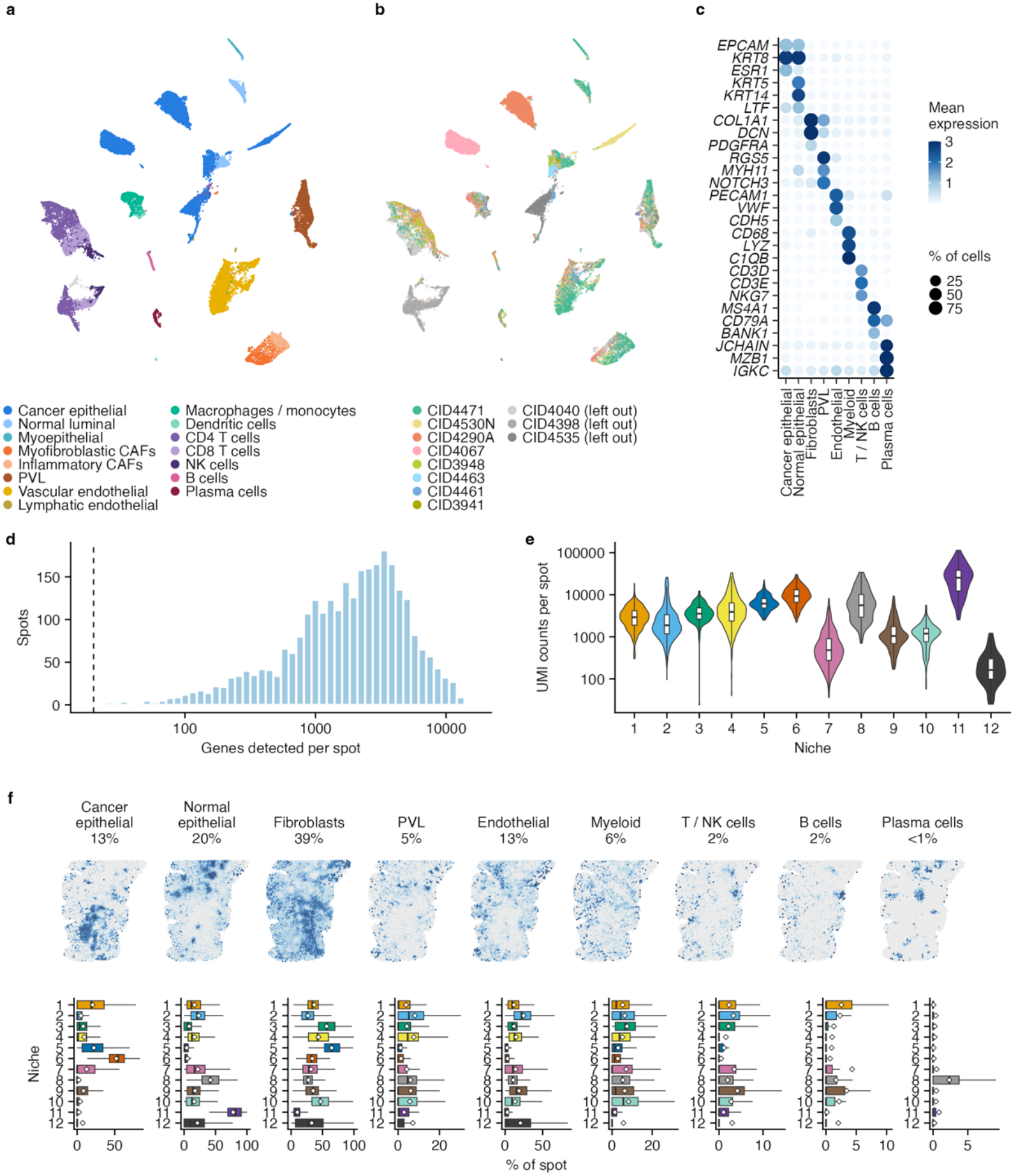
**(a)** UMAP of all 38,241 cells from the 11 HR+ tumors of the breast cancer atlas, colored by the 15 cell types used for deconvolution; gray, cycling T and myeloid cells, which were not used. **(b)** The same UMAP colored by tumor; the three tumors in gray were left out of the reference. **(c)** Marker genes in the reference cells: mean normalized expression (capped at 3) and percentage of cells expressing each gene. **(d)** Genes detected per spot (median 2,051); dashed line, filtering threshold of 20 genes. **(e)** UMI counts per spot in each niche (median of all spots 2,725). **(f)** Top: estimated proportions of nine cell-type groups per spot; percentages indicate each group’s mean proportion across spots. Bottom: the same proportions per niche; diamonds, mean. Boxes in e and f show the median and interquartile range; whiskers extend to 1.5 times the interquartile range, and outliers are not shown. Color scales of the maps span the 1^st^ to 99^th^ percentile.

**Supplementary Figure 2.**
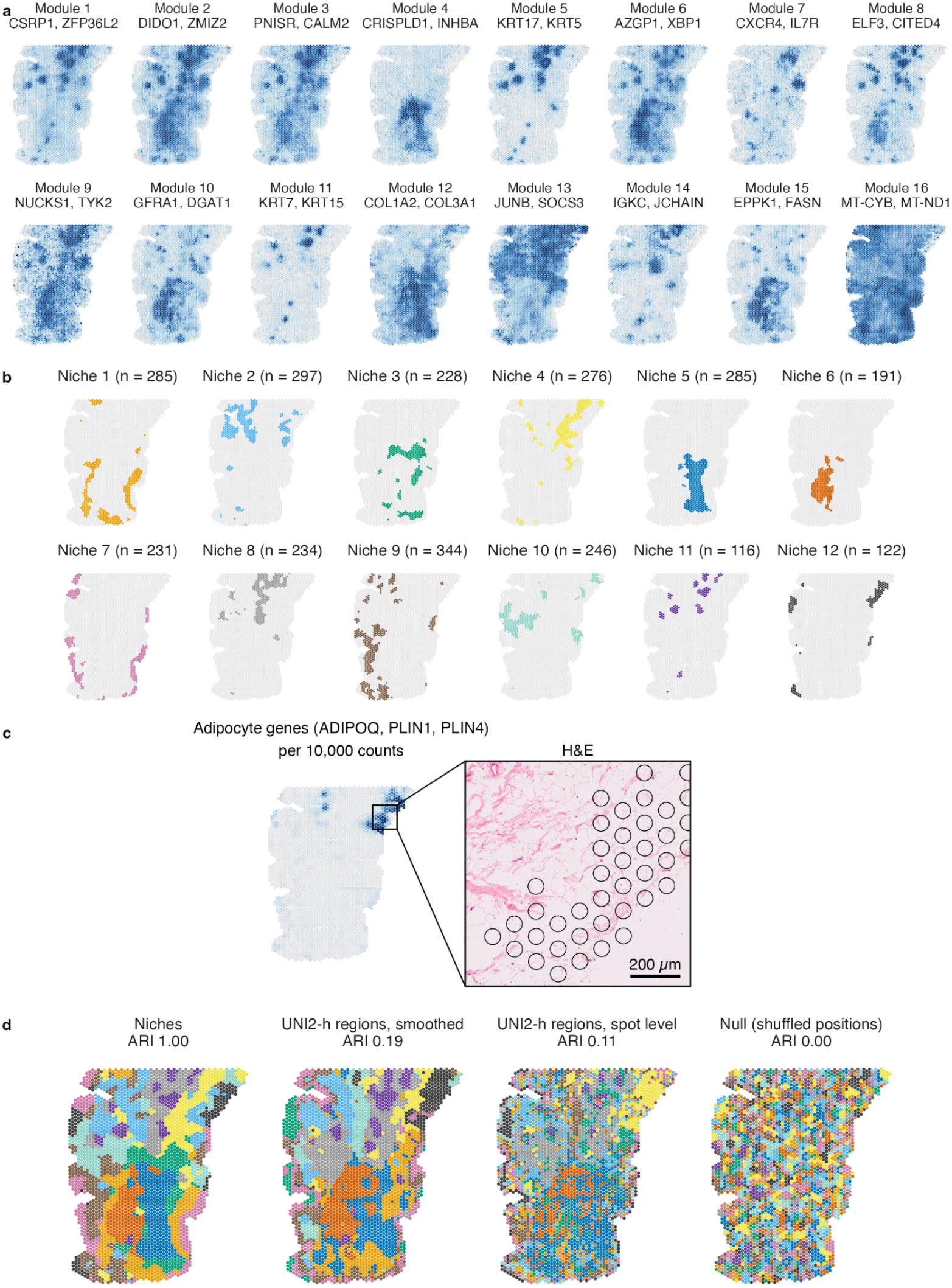
**(a)** Spatial maps of the 16 module scores, labeled with the two genes most correlated with each module; color scales span the 1^st^ to 99^th^ percentile. **(b)** Location and number of spots (n) of each niche. **(c)** Left: counts of three adipocyte genes (ADIPOQ, PLIN1, and PLIN4) per 10,000 counts, averaged with neighboring spots; the box marks the area on the right. Right: H&E image of that area, with niche 12 spots circled (scale bar, 200 µm). **(d)** The niches and the three partitions they are compared with in Fig. 2e: smoothed and spot-level UNI2-h regions and the null; each region is colored as the niche it overlaps most. Color scales of the maps in a and c span the 1^st^ to 99^th^ percentile. *ARI, adjusted Rand index with the niches*.

**Supplementary Figure 3.**
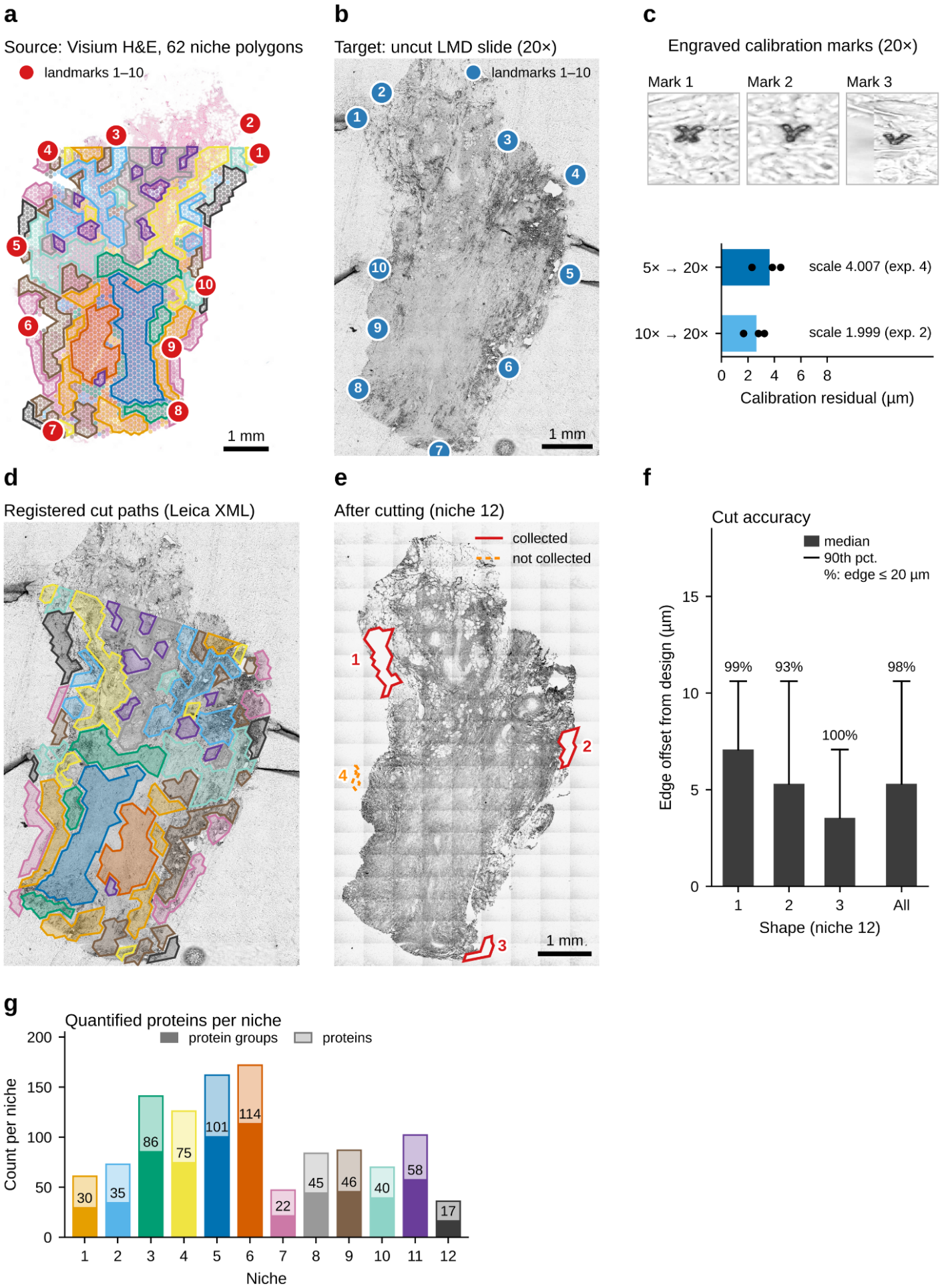
**(a)** Visium H&E-stained image; 62 polygons across 12 biological niches (each niche represented by a different color) and 10 landmarks (red). **(b)** Uncut LMD image shown in grayscale; 20× magnification, 10 landmarks (blue). **(c)** Engraved calibration marks and cross-magnification residuals; similarity fit between mark positions located independently at 5×, 10×, and 20× magnification. **(d)** Registered polygon cut paths from XML files (all niches). **(e)** Post-cut validation image after cutting niche 12; designed shapes overlaid (red, collected; dashed orange, not collected). **(f)** Post-cut accuracy of the three cut shapes of niche 12: median absolute offset between the cut edge and the designed boundary (bars) and 90^th^ percentile (lines); percentages give the fraction of edge points within 20 µm. **(g)** Quantified protein groups (solid) and proteins (shaded) per niche from the collected polygons; numbers give protein groups. Scale bars, 1 mm.

**Supplementary Figure 4.**
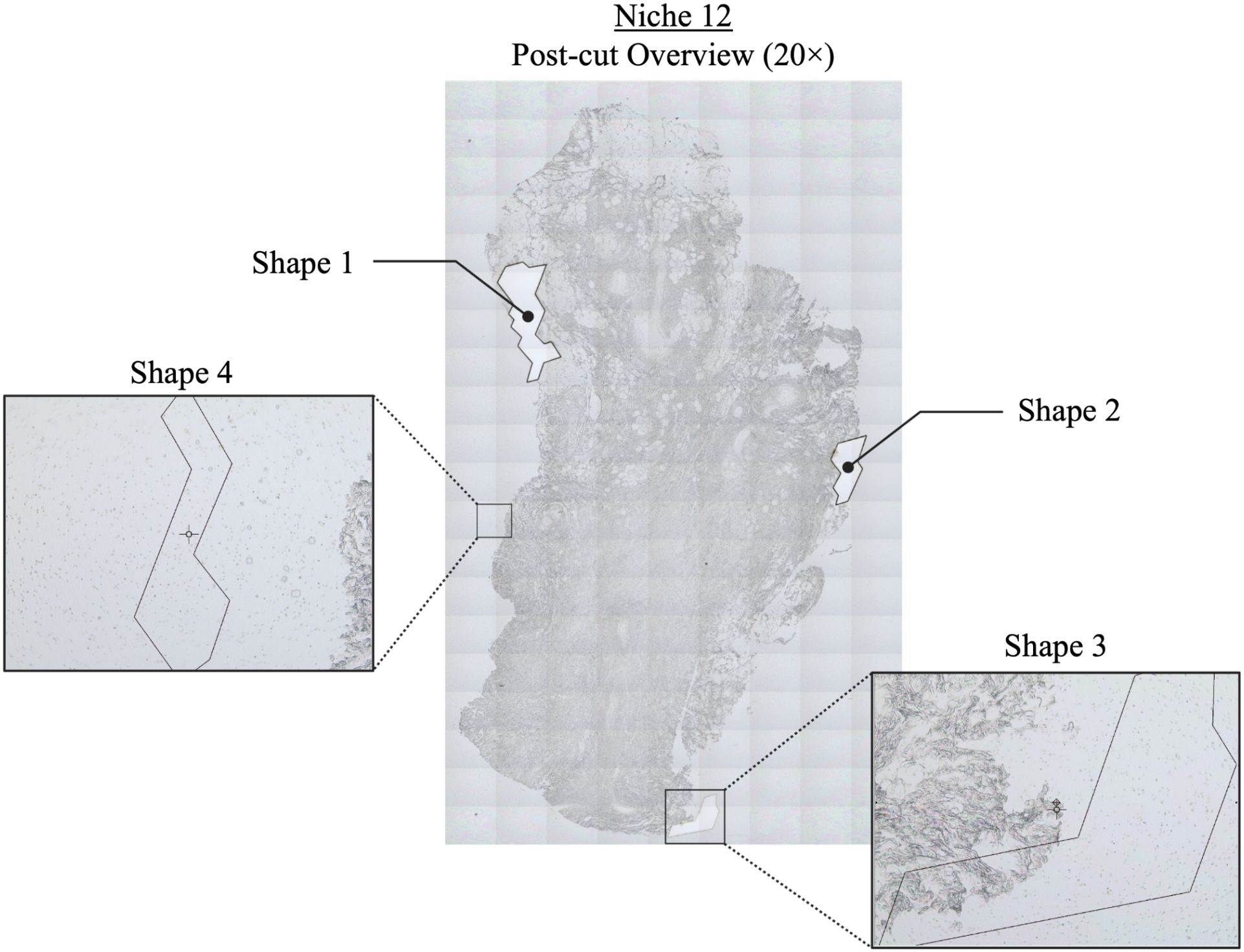
Niche 12 post-cut overview image at 20× magnification; shapes 1–3 collected; shape 4 not collected.

**Supplementary Table 1.**
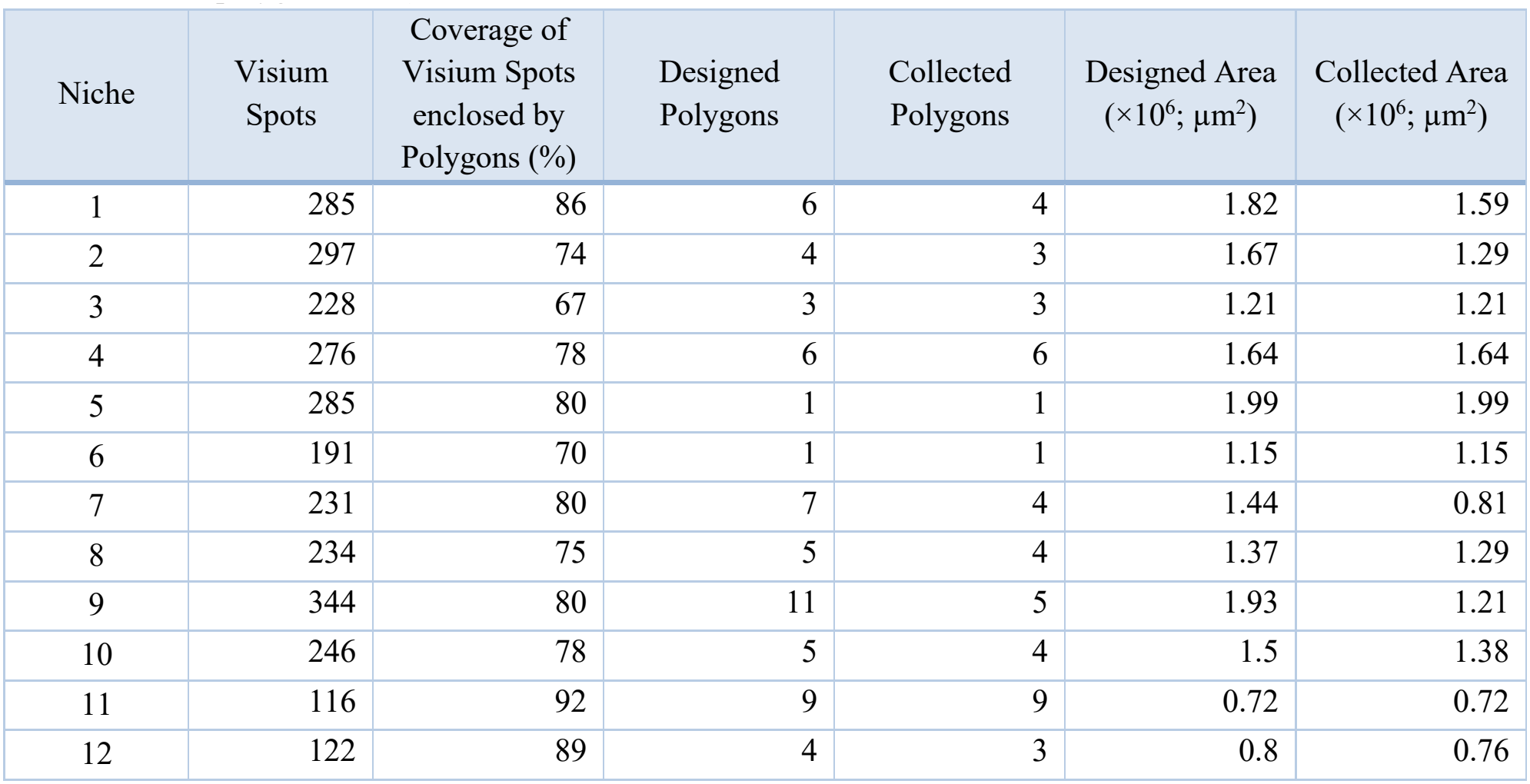
Summary of spatial transcriptomic and LMD data within niches (Visium spots, Visium-polygon coverage, designed versus collected polygons/areas).

| Niche | Visium Spots | Coverage of Visium Spots enclosed by Polygons (%) | Designed Polygons | Collected Polygons | Designed Area (×10<sup>6</sup>; µm<sup>2</sup>) | Collected Area (×10<sup>6</sup>; µm<sup>2</sup>) |
|---|---|---|---|---|---|---|
| 1 | 285 | 86 | 6 | 4 | 1.82 | 1.59 |
| 2 | 297 | 74 | 4 | 3 | 1.67 | 1.29 |
| 3 | 228 | 67 | 3 | 3 | 1.21 | 1.21 |
| 4 | 276 | 78 | 6 | 6 | 1.64 | 1.64 |
| 5 | 285 | 80 | 1 | 1 | 1.99 | 1.99 |
| 6 | 191 | 70 | 1 | 1 | 1.15 | 1.15 |
| 7 | 231 | 80 | 7 | 4 | 1.44 | 0.81 |
| 8 | 234 | 75 | 5 | 4 | 1.37 | 1.29 |
| 9 | 344 | 80 | 11 | 5 | 1.93 | 1.21 |
| 10 | 246 | 78 | 5 | 4 | 1.5 | 1.38 |
| 11 | 116 | 92 | 9 | 9 | 0.72 | 0.72 |
| 12 | 122 | 89 | 4 | 3 | 0.8 | 0.76 |

**Supplementary Table 2.** Summary of LMD and spatial proteomic data (normalized to yeast ENO1) within niches (collected areas/volumes, approximate total protein concentrations, and identified protein groups and proteins from 100 ng).

| Niche | Collected Area (×10<sup>6</sup>; µm<sup>2</sup>) | Collected Volume (×10<sup>6</sup>; µm<sup>3</sup>) | Approximate Total Protein Amount (ng) | Amount Injected for LC-MS/MS (ng) | Identified Protein Groups | Identified Proteins |
|---|---|---|---|---|---|---|
| 1 | 1.59 | 7.95 | 1590 | 100 | 30 | 61 |
| 2 | 1.29 | 6.45 | 1290 | 100 | 35 | 73 |
| 3 | 1.21 | 6.05 | 1210 | 100 | 86 | 141 |
| 4 | 1.64 | 8.20 | 1640 | 100 | 75 | 126 |
| 5 | 1.99 | 9.95 | 1990 | 100 | 101 | 162 |
| 6 | 1.15 | 5.75 | 1150 | 100 | 114 | 172 |
| 7 | 0.81 | 4.05 | 809 | 100 | 22 | 47 |
| 8 | 1.29 | 6.45 | 1290 | 100 | 45 | 84 |
| 9 | 1.21 | 6.05 | 1210 | 100 | 46 | 87 |
| 10 | 1.38 | 6.90 | 1380 | 100 | 40 | 70 |
| 11 | 0.72 | 3.60 | 720 | 100 | 58 | 102 |
| 12 | 0.76 | 3.80 | 760 | 100 | 17 | 36 |

**Supplementary Table 3.** Niches 1–12 (without enolase) injected at a fixed volume (2 µL) of various amounts (144–398 ng).

| Niche | Approximate Protein Concentration (ng/µL) | Injection Volume (µL) | Amount Injected for LC-MS/MS (ng) |
|---|---|---|---|
| 1 | 159 | 2 | 318 |
| 2 | 129 | 2 | 258 |
| 3 | 121 | 2 | 242 |
| 4 | 164 | 2 | 328 |
| 5 | 199 | 2 | 398 |
| 6 | 115 | 2 | 230 |
| 7 | 81 | 2 | 161 |
| 8 | 129 | 2 | 258 |
| 9 | 121 | 2 | 242 |
| 10 | 138 | 2 | 276 |
| 11 | 72 | 2 | 144 |
| 12 | 76 | 2 | 152 |

### Supplementary Information A

Samples A–B had approximately 500 ng of protein, while samples C–F had 250 ng, 125 ng, 360 ng, and 180 ng of protein, respectively. Peptides were desalted using C18 spin columns and reconstituted in 10 µL of mobile phase A (2% ACN/0.1% FA) for LC-MS/MS analysis. Peptides were analyzed using an EASY-nLC 1200 system coupled to an Orbitrap Exploris 480 mass spectrometer (Thermo Fisher Scientific). Samples (10 µL) were briefly loaded onto a trap column (Acclaim PepMap 100 C18, 3 µm, 20 mm × 75 µm) and separated on an analytical column (EASY-Spray C18, 2 µm, 50 cm × 75 µm). Peptides were eluted over a 60 min gradient at a flow rate of 250 nL/min, consisting of 2–40% mobile phase B (80% ACN/0.1% FA) over 40 min. MS was performed in positive ion mode with a spray voltage of 2.5 kV and a capillary temperature of 275 °C. Data were acquired using DDA, and full MS scans were collected at 60,000 FWHM with a maximum injection time of 25 ms. The top 20 most abundant precursor ions (charge states 2–6) were selected for HCD and analyzed at 15,000 resolution with a maximum injection time of 60 ms.

Raw data were analyzed using PEAKS Studio (software v13.1). The modified UniProt database (2026 release, UP000005640_9606) was searched against common contaminants of all species for protein prediction [36]. The search parameters consisted of trypsin/Lys-C as the enzyme with semi-specific digest mode with a maximum of 2 missed cleavages per peptide; the error tolerances were set to 10 ppm for the precursor mass and 0.02 Da for the fragment ions. PTMs were set as follows: carbamidomethylation as a fixed modification, with hydroxylation of proline and lysine, deamidation of asparagine and glutamine, oxidation of methionine, HexNAc, and HexNAcHex as variable modifications with a maximum of three variable PTMs allowed per peptide. Proteins with at least two unique peptides were utilized with a peptide match threshold being set to an FDR of 1%.

## Acknowledgements

We thank current and former members of the Zaia and Dries laboratories for their support and contributions to the spatial omics project and its development over time. We thank Joseph Nigro for his operation of the mass spectrometry instrumentation at the Proteomics Service Center. We thank the Boston University Chobanian & Avedisian School of Medicine, Proteomics Service Center, and Boston Medical Center.

The authors used Claude Opus 5.5 (Anthropic) to help assemble figure panels from author data and to assist with editing the manuscript text. All analyses were checked against the source data by the authors, and all text was reviewed and revised by the author. The content within this manuscript is a product of the authors’ direct work.

## Author Contributions

These authors contributed equally: Ashley Tai and Junxiang Xu.

A.T. performed LMD and mass spectrometry analysis; J.X., V.J., and R.D. performed Visium and niche analysis; J.X. and S.H. performed niche analysis, polygon design, registration, and XML export; A.C. performed mass spectrometry analysis; M.D. curated the sensitivity analysis data for **Table 1**; J.M., C.H., and N.Y.K. provided pathology resources; A.T., J.X., S.H., A.C., V.J., and R.D. wrote the manuscript text and prepared figures. All authors reviewed the manuscript. J.Z. and R.D. designed and supervised the study.

## Statements and Declarations

### Ethics

De-identified tissue was acquired from Boston Medical Center and approved by the Institutional Review Board/Boston University/Boston Medical Center (H-38678). The study was conducted in accordance with the local legislation and institutional requirements. The participant provided their written informed consent.

### Data Availability

Visium spatial transcriptomics data has been deposited in Gene Expression Omnibus. The mass spectral data files have been deposited in the ProteomeXchange Consortium (https://proteomecentral.proteomexchange.org/) via the PRIDE partner repository with the dataset identifier PXD089062 and 10.6019/PXD089062. We used the UniProt database (2026 release, UP000005640_9606, https://www.uniprot.org) modified with yeast ENO1 (P00924) for all mass spectrometric raw file searches. The packages that are part of Giotto Suite can be downloaded from https://github.com/giotto-suite. The reproducible scripts used to analyze and generate the figures in this paper can be found at https://github.com/drieslab/manuscript_2026_tglmd/.

## References

1. Wang N, Li X, Wang R, Ding Z. Spatial transcriptomics and proteomics technologies for deconvoluting the tumor microenvironment. Biotechnology Journal. 2021;16(9):2100041. doi:10.1002/biot.202100041

2. Dai X, Shen L. Advances and Trends in Omics Technology Development. Frontiers in Medicine. 2022 Jul 1;9:911861. doi:10.3389/fmed.2022.911861

3. Palla G, Fischer DS, Regev A, Theis FJ. Spatial components of molecular tissue biology. Nature Biotechnology. 2022 Mar;40(3):308–18. doi:10.1038/s41587-021-01182-1

4. Schwanhäusser B, Busse D, Li N, Dittmar G, Schuchhardt J, Wolf J, Chen W, Selbach M. Global quantification of mammalian gene expression control. Nature. 2011 May;473(7347):337–42. doi:10.1038/nature10098

5. Vogel C, Marcotte EM. Insights into the regulation of protein abundance from proteomic and transcriptomic analyses. Nature Reviews Genetics. 2012 Apr;13(4):227–32. doi:10.1038/nrg3185

6. Liu Y, Beyer A, Aebersold R. On the Dependency of Cellular Protein Levels on mRNA Abundance. Cell. 2016 Apr 21;165(3):535–50. doi:10.1016/j.cell.2016.03.014 PubMed PMID: 27104977.

7. Giesen C, Wang HAO, Schapiro D, Zivanovic N, Jacobs A, Hattendorf B, Schüffler PJ, Grolimund D, Buhmann JM, Brandt S, Varga Z, Wild PJ, Günther D, Bodenmiller B. Highly multiplexed imaging of tumor tissues with subcellular resolution by mass cytometry. Nature Methods. 2014 Apr;11(4):417–22. doi:10.1038/nmeth.2869

8. Goltsev Y, Samusik N, Kennedy-Darling J, Bhate S, Hale M, Vazquez G, Black S, Nolan GP. Deep Profiling of Mouse Splenic Architecture with CODEX Multiplexed Imaging. Cell. 2018 Aug 9;174(4):968–981.e15. doi:10.1016/j.cell.2018.07.010 PubMed PMID: 30078711.

9. Lukowski JK, Cho BK, Calderon AZ, Dianati B, Stumpo K, Snyder S, Goo YA. Advances in Spatial Multi-Omics: A Review of Multi-Modal Mass Spectrometry Imaging and Laser Capture Microdissection-LCMS Integration. Proteomics. 2025;25(21–22):151–9. doi:10.1002/pmic.202400378

10. Cho BK, Lukowski JK, Son M, Zamacona Calderon A, Levi M, Stumpo K, Snyder S, Esterling M, Goo YA. MALDI-MSI-Guided Laser Capture Microdissection Coupled with MS for Integrated Spatial Multi-Omics in Mouse Brain. Life. 2026 Jul;16(7):1177. doi:10.3390/life16071177

11. Nunes JB, Ijsselsteijn ME, Abdelaal T, Ursem R, van der Ploeg M, Giera M, Everts B, Mahfouz A, Heijs B, de Miranda NFCC. Integration of mass cytometry and mass spectrometry imaging for spatially resolved single-cell metabolic profiling. Nature Methods. 2024 Oct;21(10):1796–800. doi:10.1038/s41592-024-02392-6

12. Mund A, Brunner AD, Mann M. Unbiased spatial proteomics with single-cell resolution in tissues. Molecular Cell. 2022 Jun 16;82(12):2335–49. doi:10.1016/j.molcel.2022.05.022 PubMed PMID: 35714588.

13. Mund A, Coscia F, Kriston A, Hollandi R, Kovács F, Brunner AD, Migh E, Schweizer L, Santos A, Bzorek M, Naimy S, Rahbek-Gjerdrum LM, Dyring-Andersen B, Bulkescher J, Lukas C, Eckert MA, Lengyel E, Gnann C, Lundberg E, Horvath P, Mann M. Deep Visual Proteomics defines single-cell identity and heterogeneity. Nature Biotechnology. 2022 Aug;40(8):1231–40. doi:10.1038/s41587-022-01302-5

14. Guo W, Hu Y, Qian J, Zhu L, Cheng J, Liao J, Fan X. Laser capture microdissection for biomedical research: towards high-throughput, multi-omics, and single-cell resolution. Journal of Genetics and Genomics. 2023 Sep 1;SpatioTemporal Omics 50(9):641–51. doi:10.1016/j.jgg.2023.07.011

15. Golias M, Krupova Z, Defrenaix P, Heymann MF, Heymann D. Microdissection: Insights and progress in the era of precision medicine. Pathology - Research and Practice. 2026 Feb 1;278:156328. doi:10.1016/j.prp.2025.156328

16. Makhmut A, Qin D, Fritzsche S, Nimo J, König J, Coscia F. A framework for ultra-low-input spatial tissue proteomics. Cell Systems. 2023 Nov 15;14(11):1002–1014.e5. doi:10.1016/j.cels.2023.10.003 PubMed PMID: 37909047.

17. Dong R, Yuan GC. SpatialDWLS: accurate deconvolution of spatial transcriptomic data. Genome Biology. 2021 May 10;22(1):145. doi:10.1186/s13059-021-02362-7

18. Wu SZ, Al-Eryani G, Roden DL, Junankar S, Harvey K, Andersson A, Thennavan A, Wang C, Torpy JR, Bartonicek N, Wang T, Larsson L, Kaczorowski D, Weisenfeld NI, Uytingco CR, Chew JG, Bent ZW, Chan CL, Gnanasambandapillai V, Dutertre CA, Gluch L, Hui MN, Beith J, Parker A, Robbins E, Segara D, Cooper C, Mak C, Chan B, Warrier S, Ginhoux F, Millar E, Powell JE, Williams SR, Liu XS, O’Toole S, Lim E, Lundeberg J, Perou CM, Swarbrick A. A single-cell and spatially resolved atlas of human breast cancers. Nature Genetics. 2021 Sep;53(9):1334–47. doi:10.1038/s41588-021-00911-1

19. Dries R, Zhu Q, Dong R, Eng CHL, Li H, Liu K, Fu Y, Zhao T, Sarkar A, Bao F, George RE, Pierson N, Cai L, Yuan GC. Giotto: a toolbox for integrative analysis and visualization of spatial expression data. Genome Biology. 2021 Mar 8;22:78. doi:10.1186/s13059-021-02286-2 PubMed PMID: 33685491; PubMed Central PMCID: PMC7938609.

20. Dewez F, Martin-Lorenzo M, Herfs M, Baiwir D, Mazzucchelli G, De Pauw E, Heeren RMA, Balluff B. Precise co-registration of mass spectrometry imaging, histology, and laser microdissection-based omics. Analytical and Bioanalytical Chemistry. 2019 Sep 1;411(22):5647–53. doi:10.1007/s00216-019-01983-z

21. Liotta LA, Pappalardo PA, Carpino A, Haymond A, Howard M, Espina V, Wulfkuhle J, Petricoin E. Laser Capture Proteomics: spatial tissue molecular profiling from the bench to personalized medicine. Expert Review of Proteomics. 2021 Oct 3;18(10):845–61. doi:10.1080/14789450.2021.1984886 PubMed PMID: 34607525.

22. Chen RJ, Ding T, Lu MY, Williamson DFK, Jaume G, Song AH, Chen B, Zhang A, Shao D, Shaban M, Williams M, Oldenburg L, Weishaupt LL, Wang JJ, Vaidya A, Le LP, Gerber G, Sahai S, Williams W, Mahmood F. Towards a general-purpose foundation model for computational pathology. Nature Medicine. 2024 Mar;30(3):850–62. doi:10.1038/s41591-024-02857-3

23. Liberzon A, Birger C, Thorvaldsdóttir H, Ghandi M, Mesirov JP, Tamayo P. The Molecular Signatures Database Hallmark Gene Set Collection. Cell Systems. 2015 Dec 23;1(6):417–25. doi:10.1016/j.cels.2015.12.004

24. The Gene Ontology Consortium. The Gene Ontology knowledgebase in 2026. Nucleic Acids Research. 2026 Jan 6;54(D1):D1779–92. doi:10.1093/nar/gkaf1292

25. Chen JG, Chávez-Fuentes JC, O’Brien M, Xu J, Ruiz EC, Wang W, Amin I, Sheridan JP, Shin SC, Hasyagar SV, Sarfraz I, Guckhool P, Sistig A, Jarzabek V, Yuan GC, Dries R. Giotto Suite: a multiscale and technology-agnostic spatial multiomics analysis ecosystem. Nature Methods. 2025 Oct;22(10):2052–64. doi:10.1038/s41592-025-02817-w

26. Mernie E, Zaia J. Spatial Profiling of Glycosaminoglycans (GAGomics) From Laser Microdissected Mouse Brain. Molecular & Cellular Proteomics: MCP. 2026 Feb 19;25(3):101533. doi:10.1016/j.mcpro.2026.101533 PubMed PMID: 41722777; PubMed Central PMCID: PMC13010399.

27. 10x Genomics. Visium Spatial Gene Expression for FFPE: User Guide [User Guide] [Internet]. 10x Genomics; 2023 [cited 2026 Dec 14]. User Guide no.: CG000407. Available from: https://cdn.10xgenomics.com/image/upload/q_auto/v1695417748/support-documents/CG000407_VisiumSpatialGeneExpressionforFFPE_UserGuide_RevE.pdf

28. Liberzon A, Subramanian A, Pinchback R, Thorvaldsdóttir H, Tamayo P, Mesirov JP. Molecular signatures database (MSigDB) 3.0. Bioinformatics. 2011 Jun 1;27(12):1739–40. doi:10.1093/bioinformatics/btr260

29. Korotkevich G, Sukhov V, Budin N, Shpak B, Artyomov MN, Sergushichev A. Fast gene set enrichment analysis [Internet]. bioRxiv; 2021 [cited 2026 Dec 16]. p. 060012. Available from: https://www.biorxiv.org/content/10.1101/060012v3 doi:10.1101/060012

30. Leica Microsystems CMS GmbH. Leica LMD Protocol Guide: Protocol Guide for Leica Microsystems Laser Microdissection Systems [Protocol Guide]. Wetzlar, Germany: Leica Microsystems CMS GmbH; 2026 May. p. 102. Protocol Guide MC–0013000.

31. Tsantilas KA, Merrihew GE, Robbins JE, Johnson RS, Park J, Plubell DL, Canterbury JD, Huang E, Riffle M, Sharma V, MacLean BX, Eckels J, Wu CC, Bereman MS, Spencer SE, Hoofnagle AN, MacCoss MJ. A Framework for Quality Control in Quantitative Proteomics. Journal of Proteome Research. 2024 Oct 4;23(10):4392–408. doi:10.1021/acs.jproteome.4c00363

32. Milo R. What is the total number of protein molecules per cell volume? A call to rethink some published values. Bioessays. 2013 Dec;35(12):1050–5. doi:10.1002/bies.201300066 PubMed PMID: 24114984; PubMed Central PMCID: PMC3910158.

33. Thermo Fisher Scientific. Pierce C18 Spin Columns User Guide [User Guide] [Internet]. Rockford, IL: Thermo Fisher Scientific; 2022 Dec [cited 2026 Dec 14]. User Guide no.: MAN0011495. Available from: https://documents.thermofisher.com/TFS-Assets/LSG/manuals/MAN0011495_Pierce_C18_SpinCol_UG.pdf

34. Zhang J, Xin L, Shan B, Chen W, Xie M, Yuen D, Zhang W, Zhang Z, Lajoie GA, Ma B. PEAKS DB: De Novo Sequencing Assisted Database Search for Sensitive and Accurate Peptide Identification. Molecular & Cellular Proteomics. 2012 Apr 1;11(4):M111.010587. doi:10.1074/mcp.M111.010587 PubMed PMID: 22186715.

35. The UniProt Consortium. UniProt: the Universal Protein Knowledgebase in 2025. Nucleic Acids Research. 2025 Jan 6;53(D1):D609–17. doi:10.1093/nar/gkae1010

36. Liu Y, DiStasio M, Su G, Asashima H, Enninful A, Qin X, Deng Y, Nam J, Gao F, Bordignon P, Cassano M, Tomayko M, Xu M, Halene S, Craft JE, Hafler D, Fan R. High-plex protein and whole transcriptome co-mapping at cellular resolution with spatial CITE-seq. Nature Biotechnology. 2023 Oct;41(10):1405–9. doi:10.1038/s41587-023-01676-0

